# Phosphorylation of Tom70 is a metabolic regulator of mitochondria-ER contacts

**DOI:** 10.64898/2026.12.12.773546

**Authors:** Antonio Mario Kobaš, Mayra Moß, Patricia Bartschies, Verian Bader, Konstanze F. Winklhofer, Joachim Rassow, Sebastian Kreimendahl

**Author notes:** Contributed equally (Antonio Mario Kobaš, Sebastian Kreimendahl).

## Abstract

Mitochondria-ER contact sites (MERCS) are crucial hubs for a myriad of cellular functions. However, how MERCS are regulated in response to metabolic signals remains poorly understood. Using yeast as a model, we show that the ER sterol transporter Lam6 associated with the translocase of the outer mitochondrial membrane (TOM) complex in a Tom70-dependent manner to form a membrane-spanning supercomplex. Lam6-Tom70-mediated MERCS increased during respiratory growth and decreased during high glucose availability. This metabolic regulation is mediated by phosphorylation of Tom70, which mitigated its interaction with Lam6 and the TOM complex. We found that overexpression of Lam6 increased mitochondrial ergosterol and that the formation of the Lam6-Tom70 tether dampened mitochondrial respiration. Thus, the regulation of Lam6-Tom70-mediated MERCS is a means to modulate mitochondrial function in response to the metabolic state of the cell.

**GRAPHICAL ABSTRACT:** 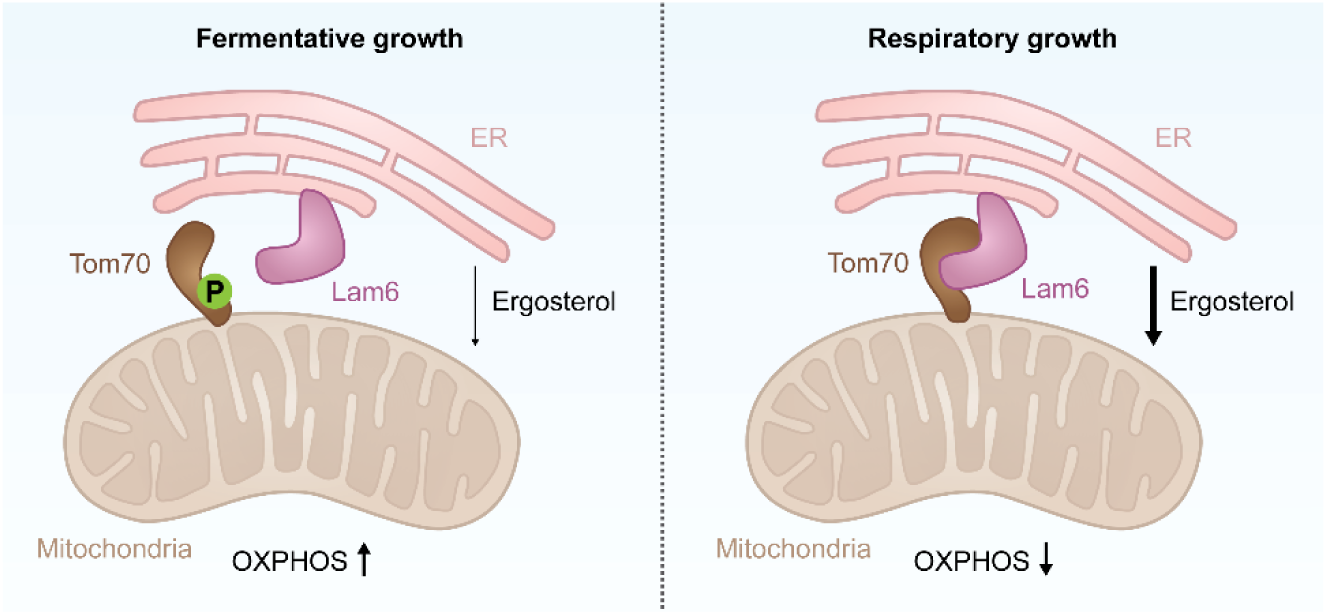

## INTRODUCTION

Membrane contact sites (MCS) are now well established to mediate communication between organelles (Zung and Schuldiner, 2020). MCS are regions of close membrane apposition between two organelles, usually between 10 – 80 nm, which are mediated by tethering proteins (Scorrano et al., 2019). Membrane contacts between the endoplasmic reticulum (ER) and mitochondria are crucial for a myriad of functions and biosynthetic pathways (Lee and Min, 2018). Mitochondria-ER contact sites (MERCS) were described in the early 1950s, but it took almost four decades until an initial function was demonstrated; this MCS was shown to be the site of phospholipid synthesis and non-vesicular transport between the ER and mitochondria (Bernhard et al., 1952; Bernhard and Rouiller, 1956; Vance, 1990).

Since then, some headway has been made in understanding the function of MERCS and identifying the proteins that mediate their formation. In yeast, the ER-mitochondria encounter structure (ERMES) complex tethers both organelles and mediates the non-vesicular exchange of lipids (John Peter et al., 2022; Kornmann et al., 2009) . Similarly, the ER membrane protein complex (EMC) mediates contacts with mitochondria to facilitate the transfer of ER-derived phosphatidylserine (Lahiri et al., 2014). Additionally, the ER tail-anchored protein Lam6/Ltc1 and the outer mitochondrial membrane (OMM) receptors Tom70 and its low-abundance paralog Tom71 were shown to mediate the formation of MERCS (Elbaz-Alon et al., 2015; Murley et al., 2015).

The individual functions of Tom70 and Lam6 are well defined — Tom70 is a receptor that dynamically associates with the translocase of the outer mitochondrial membrane (TOM) complex and Lam6 is a conserved sterol transporter (El Atab et al., 2025; Elbaz-Alon et al., 2015; Gatta et al., 2015; Kreimendahl and Rassow, 2020; Kreimendahl et al., 2020; Murley et al., 2015; Tong et al., 2018). The additional interaction of Lam6 with Vac8 at ER-vacuole contact sites highlights its function as an important regulator for the coordination of membrane contacts (Elbaz-Alon et al., 2015; Murley et al., 2015). However, the decisive signals that direct Lam6 to a specific membrane system are not known. Metabolic regulation of organelle contact sites has previously been shown for the mitochondria-vacuole interface and MCS between the vacuole and lipid droplets (Alvarez-Guerra et al., 2024; Diep et al., 2024; Hönscher et al., 2014). How ER-mitochondria contact sites are remodeled in response to the metabolic state of the cell is currently not clear (Kors et al., 2022).

Here, we show that Lam6 associates with the TOM complex to form a membrane-spanning supercomplex between the ER and the mitochondria in a Tom70-dependent manner. Lam6-Tom70-mediated MERCS were increased during yeast growth on a carbon source that promoted mitochondrial respiration. During high glucose availability, however, the formation of this contact site was diminished. We pinpoint this metabolic regulation to the phosphorylation of Tom70, which prevented its interaction with Lam6 and the TOM complex. The overexpression of Lam6 increased mitochondrial ergosterol and the formation of the Lam6-Tom70 tether dampened mitochondrial function. Our study shows that the phosphorylation of Tom70 is as a master off-switch for Lam6-TOM supercomplex formation and reveals a mechanism to modulate mitochondrial function through regulation of MERCS.

## RESULTS

### Lam6 interacts with the TOM complex in a Tom70-dependent manner to form a membrane-spanning complex

Tom70 dynamically associates with the TOM complex in the mitochondrial outer membrane to promote the biogenesis of newly synthesized mitochondrial proteins. However, it is not known if Lam6-bound Tom70 is still able to interact with other TOM members, or if these two interactions are mutually exclusive. To test if Lam6 is located in proximity to the TOM complex we used a split GFP system (β-strands 1-10, “GFP_1-10_” / β-strand 11, “GFP_11_”) that reports on close protein proximity by fluorescence complementation (Kakimoto et al., 2018). To this end, we ectopically co-expressed GFP_1-10_-Lam6 with either GFP_11_-Tom22 or GFP_11_-Tom5, both fusion proteins of TOM complex subunits, and visualized ER-mitochondria contact sites using super-resolved structured illumination microscopy (SIM) of live yeast (Fig. S1 A-B). Our sensor revealed the presence of contact sites in punctate patterns at mitotracker-labeled mitochondria and mScarlet-labeled ER, indicating that Lam6-mediated contact sites are formed in close proximity to the TOM complex (Fig. 1 A). To visualize the extent of the interaction of Lam6 with the TOM complex in the three-dimensional space, we created a 3D-surface model of yeast cells expressing GFP_11_-Tom5 and GFP_1-10_-Lam6, confirming the complementation of the split reporters (Fig. S2 A). Next, we set out to determine if the proximity of Lam6 to the TOM complex depends on its mitochondrial binding partner Tom70. To this end, we ectopically co-expressed GFP_11_-tagged TOM complex subunits and GFP_1-10_-Lam6 in yeast cells and performed live microscopy (Fig. 1 B, Fig. S1 A-B). In line with our findings using Tom22 or Tom5 fusion reporters (Fig. 1 A), we observed GFP complementation using either Tom70, Tom20, Tom22 or Tom5 as OMM localized split reporters (Fig. 1 B-C). However, no complementation was observed after expressing these fusion proteins in *tom70/71Δ* yeast (lacking both Tom70 and Tom71), suggesting that Tom70/71 are crucial for recruiting Lam6 to the TOM complex (Fig. 1 B-C). Furthermore, formation of Lam6-Tom70 constructs did not require an intact ERMES complex, as we observed GFP reconstitution after expressing GFP_1-10_-Lam6 and GFP_11_-Tom22 in *mdm34Δ* or *mmm1Δ* yeast cells, which are unable to assemble ERMES (Fig. S2 B).

**Fig. 1:**
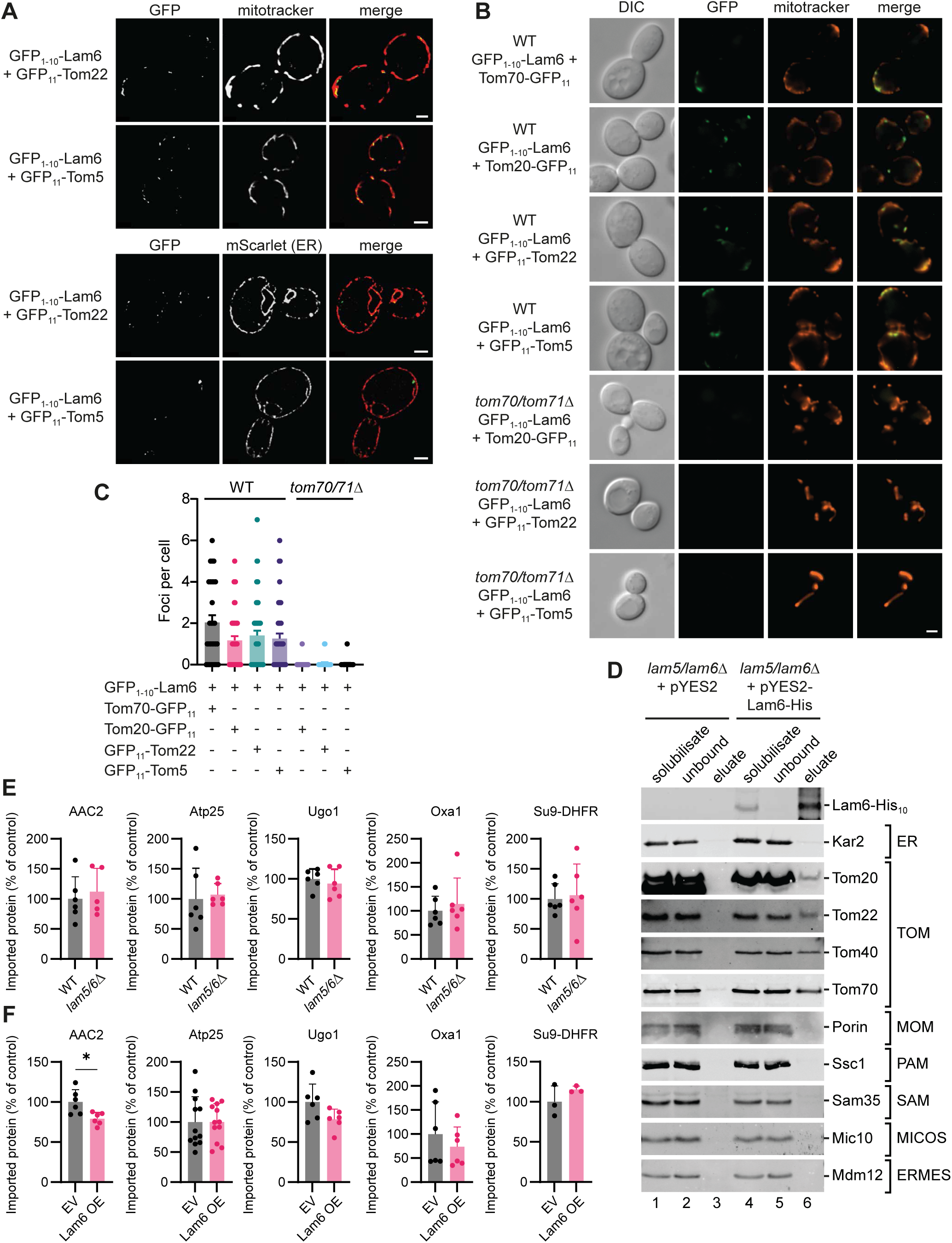
Lam6 interacts with the TOM complex in a Tom70-dependent manner. **(A)** Super-resolved structured illumination (SIM) microscopy of live WT yeast cells expressing GFP_1-10_-Lam6 and GFP_11_-Tom5 or GFP_11_-Tom22. Mitochondria were stained using mitotracker red and the ER was labeled by expression of Kar(1-45)-mScarlet-HDEL. Scale bars are 2 µm. **(B)** Fluorescence imaging of live WT yeast or cells lacking mitochondrial outer membrane proteins Tom70/Tom71 expressing different split GFP reporter proteins. Cells were imaged in the exponential phase and mitochondria were stained using mitotracker orange. Scale bar is 2 µm. **(C)** Quantification of (B). **(D)** Recovery of ectopically expressed His_10_-tagged Lam6 from solubilized crude mitochondrial fractions obtained from *lam5/lam6Δ* yeast cells and subsequent test for co-purified proteins of the mitochondrial outer membrane. **(E)** Analysis of the import of Tom70 substrates. Radiolabeled in vitro-synthesized proteins were incubated with 30 µg mitochondria isolated from WT or *lam5/lam6Δ* yeast strains for 10 min at 25 °C. After proteinase K treatment, imported protein levels were quantified using the software Aida Image Analyzer V.4.19. AAC2, ADP/ATP translocase 2; Su9-DHFR, ATP synthase subunit 9 (1-69) fused to mouse dihydrofolate reductase (DHFR), (n > 3; t test; error bars show SEM). **(F)** Analysis of the import of radiolabeled in vitro-synthesized proteins into mitochondria isolated from empty vector-transformed yeast (EV) or cells expressing Lam6 under control of the *GAL1* promoter (overexpression, Lam6 OE) using the set-up described in (E) (n > 3; *: p < 0.05; t test; error bars show SEM).

Bimolecular fluorescence complementation assays, such as split GFP, report on the proximity of proteins, but not on direct protein-protein interaction (Eisenberg-Bord et al., 2016). To confirm that Tom70 directly interacted with the TOM complex when bound to Lam6, we isolated His-tagged Lam6 from mitochondrial fractions after digitonin solubilization (Fig. 1 D). We found that Tom70 and TOM complex subunits Tom20, Tom22, Tom40 were present in Lam6-associated complex purifications, whereas we did not detect OMM protein Porin, the matrix protein Ssc1, or subunits of other mitochondrial protein complexes such as SAM, MICOS, or ERMES. Lam6 therefore interacts with the TOM complex in a Tom70-dependent manner by forming a membrane-spanning supercomplex between the ER and the mitochondria.

Given the role of Tom70 in mitochondrial biogenesis, we next asked if recruitment of Lam6 to the TOM complex impacts mitochondrial protein import. To this end, we synthesized different [^35^S]-labeled Tom70 clients in reticulocyte lysate and monitored their import into mitochondrial fractions isolated from WT or *lam5/6Δ* yeast (lacking Lam6 and its paralog Lam5) (Fig. 1 E). We found that the deletion of *lam5/6* did not impair the import of Tom70 clients (Ugo1, Atp25, AAC2, Oxa1) or Tom70-independent proteins (Su9-DHFR). In line with these findings, mitochondria isolated from *lam5/6Δ* cells showed similar amounts of mitochondrial proteins as wildtype mitochondria (Fig. S2 C). Moreover, mitochondrial targeting of the Tom70 client proteins ADP/ATP carrier 2 (AAC2) and Ugo1 was unaffected in *lam5/6Δ* yeast (Fig. S2 D). We next tested whether binding of Lam6 to Tom70 interfered with its import function. Although overexpression of Lam6 decreased the import of AAC2 by about 20%, the import of other Tom70 substrates and total protein levels in isolated mitochondria were not affected (Fig. 1 F, S2 E).

These results indicate that the presence of Lam5/6 at the TOM complex does not mitigate mitochondrial protein import, suggesting that the Lam6-TOM supercomplex allows for functional mitochondrial biogenesis.

### Lam6-Tom70-mediated contact sites are metabolically regulated

Lam6 is an important regulator for the coordination of ER-mitochondria and ER-vacuole contact sites (Elbaz-Alon et al., 2015; Murley et al., 2015). However, how Lam6 distribution in the cell is regulated mechanistically is unknown. Previous studies have shown that several other membrane contact sites in yeast are metabolically regulated (Alvarez-Guerra et al., 2024; Diep et al., 2024; Hönscher et al., 2014). To determine if the cellular localization of Lam6 is dependent on the metabolic state of the cell, we expressed a Lam6-GFP fusion protein in yeast cells grown on fermentable or respiration-inducing carbon sources and visualized its localization using live fluorescence microscopy (Fig. 2 A, S3 A). For this purpose, cells were grown in media containing 2% glucose to logarithmic phase, transferred to fresh synthetic media containing either 2% glucose or 3% glycerol and grown for another 4 hours. Glycerol served as a respiration-inducing carbon source that feeds into the TCA cycle and mitochondrial respiratory chain (Xiberras et al., 2019). Yeast cultured in fresh glucose media showed only a partial overlap of Lam6-GFP with the mitochondrial marker mitotracker (Fig. 2 A). In contrast, yeast cells grown on glycerol exhibited a Lam6-GFP pattern that paralleled the mitotracker signal (Fig. 2 A). We next tested if the loss of mitochondrial localization of Lam6 on glucose media is caused by its redistribution to the vacuole. Indeed, we found that Lam6 was largely localized at the vacuole during high glucose availability (Fig. 2 B). Thus, the cellular localization of Lam6 at the vacuole or the mitochondria is dependent on the metabolic state of the cell.

**Fig. 2:**
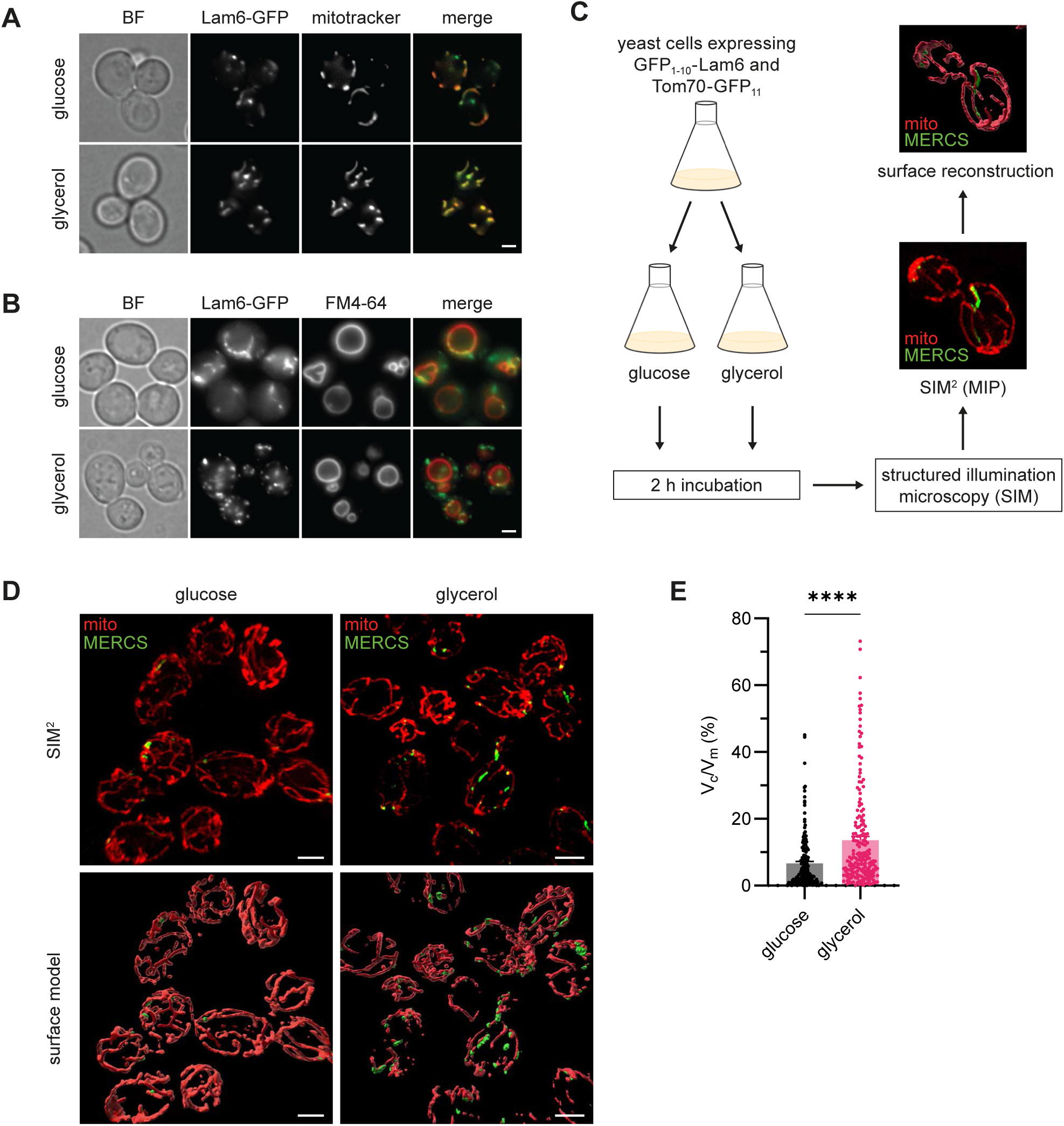
Mitochondrial localization of Lam6 is dependent on the metabolic state of the cell. **(A)** Fluorescence imaging of Lam6-GFP-expressing yeast cells grown on different carbon sources. Cells were grown until reaching the exponential phase on glycerol-containing media, then switched to either glycerol or glucose as carbon source and incubated for 4 h. Mitochondria were stained using mitotracker orange, scale bar is 2 µm. BF, bright-field. **(B)** Fluorescence imaging of yeast cells expressing Lam6-GFP. Cells were grown as described in (A) and vacuoles were stained using FM4-64. Scale bar is 2 µm. BF, bright-field. **(C)** Workflow to prepare yeast cultures for super-resolved structured illumination (SIM) imaging and subsequent quantification of Lam6-Tom70-mediated ER-mitochondria contact sites. **(D)** Super-resolved SIM of ER-mitochondria contact sites mediated by Lam6 and Tom70. GFP_1-10_-Lam6 and Tom70-GFP_11_ expressing cells were grown on glucose or glycerol and subsequently imaged live using the SIM^2^ mode. Segmentation of mitochondria or contact sites was automated using Fiji Labkit and surface models were created using Imaris 9.9.1. The same segmentation algorithm was applied to both conditions (glucose vs. glycerol). Mitochondria were stained using mitotracker red and scale bars are 3 µm. **(E)** Quantification of the ratio of the contact site volume to mitochondria volume (V_C_/V_M_) per cell using Imaris 9.9.1 from the surface models created in (D). In total >180 cells were analyzed for each condition. Error bars show SEM and statistical analysis was performed using a non-parametric Mann-Whitney U test.

To test if respiratory growth leads to an increase of Lam6-Tom70 mediated MERCS, we set out to determine the extent of these contacts under different metabolic conditions. For this purpose, we ectopically expressed GFP_1-10_-Lam6 and Tom70-GFP_11_ in yeast that was grown to logarithmic phase on synthetic media containing 2% glucose, transferred the cells to fresh synthetic media containing either 2% glucose or 3% glycerol and incubated for another 2 hours. We then visualized the cells using super-resolved structured illumination microscopy (SIM), identified contacts and mitochondria using machine learning and created corresponding surface models (Fig. 2 C). We determined the volumes of mitochondria (V_M_) and contact sites (V_C_) using these surface models and calculated the ratio of contact volume to mitochondrial volume per cell (V_C_/V_M_) to quantify Lam6-Tom70 MERCS formation (Fig. 2 D-E). We found that during growth on glycerol, Lam6-Tom70 contacts were more abundant and larger in volume when compared to cells grown on fresh glucose, resulting in a 2-fold increase of V_C_/V_M_ (14.1 on glycerol vs. 6.6 on glucose), suggesting an upregulation of MERCS during respiratory growth.

Taken together, these results support a function of the Lam6-Tom70 tether in the metabolic regulation of ER-mitochondria contact sites.

### Phosphorylation of Tom70 regulates its interaction with Lam6 and the TOM complex

The formation of the Lam6-Tom70 tether is increased within hours after inducing respiratory growth (Fig. 2 D-E). We therefore asked whether Lam6-Tom70 contacts were regulated by post-translational modifications. Tom70 is phosphorylated by the protein kinase A (PKA) on its serine 174 (S174) during growth on fermentable carbon sources (Schmidt et al., 2011). To determine if this phosphorylation affects its interaction with Lam6, we purified Tom70 from *E. coli*, pretreated the protein with PKA and tested binding to in vitro synthesized Lam6. Using this binding assay, we found that pre-treating Tom70 with PKA lead to a 60% reduction of Lam6 binding, indicating that phosphorylation of Tom70 impairs its interaction with Lam6 (Fig. 3 A). PKA treatment similarly impaired binding of Lam6 to isolated yeast mitochondria (Fig. 3 B). To further explore the impact of this phosphorylation on the interaction with Lam6 in vitro and in cells, we generated phosphomutants of Tom70 by exchanging serine 174 with either a glutamate (S174E) or alanine (S174A) resulting in a phospho-mimetic or non-phosphorylated variant, respectively. We observed a 70% reduction in binding of Lam6 to the phosphomimetic variant Tom70_S174E_ compared to the non-phosphorylated variant Tom70_S174A_ (Fig. 3 C). The reduction of binding of Lam6 to phosphomimetic Tom70 was therefore comparable to the reduction of binding to Tom70 phosphorylated by PKA, confirming the viability of the phosphomimetic Tom70 variants. To test if phosphorylation of S174 also regulates binding of Lam6 to Tom70 at mitochondria, we isolated mitochondrial fractions from *tom70/71Δ* yeast cells ectopically expressing either Tom70_S174E_ or Tom70_S174A_. We found that binding of Lam6 to mitochondria of yeast expressing Tom70_S174E_ was reduced by about 80% which is comparable to the binding efficiency of Lam6 to mitochondria isolated from untransformed *tom70/71Δ* cells (Fig. 3 D-E).

**Fig. 3:**
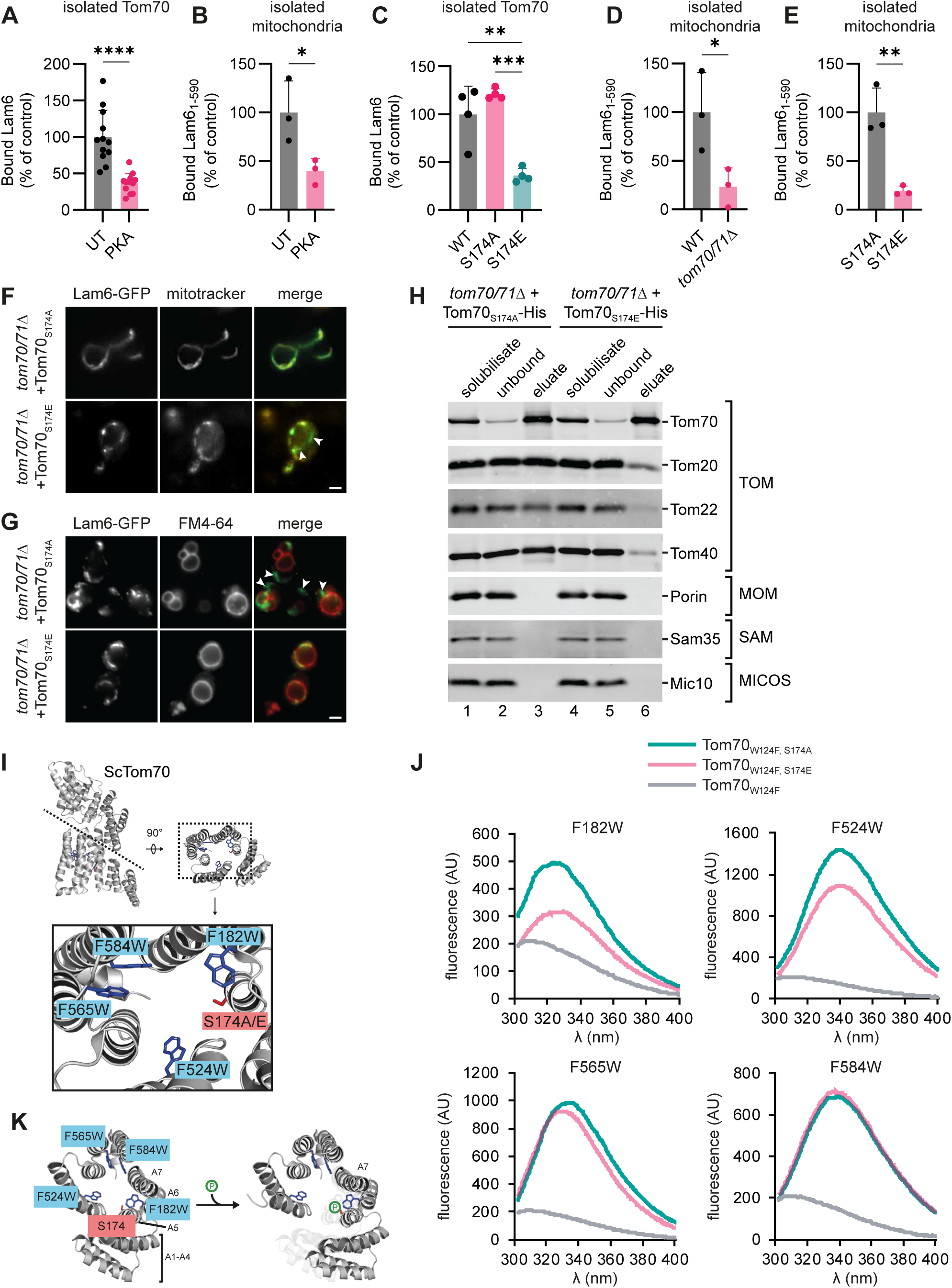
Phosphorylation of Tom70 regulates its binding to Lam6 and the TOM complex. **(A)** In vitro binding of [^35^S]Lam6 to Tom70_38-617_ isolated from *E. coli* using Ni-NTA beads after pretreatment with 25 U/µL protein kinase A (PKA) (n = 12; error bars show SEM; ****: p < 0.0001; t test). UT, untreated. **(B)** Binding of [^35^S]Lam6_1-590_ to isolated mitochondrial fractions pretreated with 25 U/mg mitochondrial protein PKA (n = 3; error bars show SEM; *: p < 0.05; t test). UT, untreated. **(C)** In vitro binding of [^35^S]Lam6 to Tom70_38-617_ variants S174A and S174E isolated from *E. coli* using Ni-NTA beads (n ≥ 3; error bars show SEM; ****: p < 0.0001; one-way ANOVA). **(D)** Binding of [^35^S]Lam6_1-590_ to mitochondrial fractions isolated from WT yeast or cells lacking Tom70/71 (n = 3; error bars show SEM; *: p < 0.05: t test). **(E)** Binding of [^35^S]Lam6_1-590_ to mitochondrial fractions isolated from yeast cells expressing the variants Tom70_S174A_ or Tom70_S174E_ in a *tom70/71Δ* background (n = 3; error bars show SEM; **: p < 0.005: t test). **(F)** Live fluorescence imaging of Lam6-GFP in *tom70/71Δ* yeast expressing Tom70_S174A_ or Tom70_S174E_. Mitochondria were stained with mitotracker orange and cells were imaged in the exponential phase. Scale bar is 2 µm. **(G)** Same set-up as described in (F) with the distinction that instead of mitochondria the vacuoles were labeled using the dye FM4-64. Scale bar is 2 µm. **(H)** Isolation of His-tagged Tom70 variants from crude mitochondrial fractions isolated from *tom70/71Δ* yeast expressing either Tom70_S174A_-His_10_ or Tom70_S174E_-His_10_ using Ni-NTA. **(I)** Structural model of yeast Tom70 (PDB: 2GW1) indicating the localization of amino acids S174, F182, F524, F565 and F584 which were exchanged with tryptophan for fluorescence spectroscopy of isolated Tom70. **(J)** Tryptophan fluorescence spectroscopy analysis of the purified Tom70 variants. Solutions containing 1.5 µM Tom70 were excited at 295 nm and emission spectra were recorded between 302 – 400 nm at 25 °C. A tryptophan-less variant, Tom70_W124F_, was recorded to determine the background fluorescence of Tom70. **(K)** Proposed model of structural changes in the N-terminal domain of Tom70 induced by phosphorylation of S174. A1-A7 indicate α-helices 1-7 of Tom70.

To test the implications of Tom70 phosphorylation for the mitochondrial localization of Lam6 in live cells, we expressed Lam6-GFP in *tom70/71Δ* yeast expressing either Tom70_S174A_ or Tom70_S174E_. We found that while Lam6-GFP was predominantly localized to the mitochondria in cells expressing Tom70_S174A_, it additionally localized to non-mitochondrial structures in cells expressing Tom70_S174E_ (Fig. 3 F). Given that Lam6 can also bind the vacuolar protein Vac8, we tested if these non-mitochondrial structures could represent the yeast vacuole. Indeed, whereas Lam6-GFP was mainly found at non-vacuolar structures in cells expressing Tom70_S174A_, Lam6-GFP was largely localized to the vacuole in cells expressing Tom70_S174E_ (Fig. 3 G).

Tom70 is known to dynamically associate with the TOM complex in mitochondrial biogenesis (Araiso et al., 2019; Dekker et al., 1998; Tucker and Park, 2019). However, the signals that mediate the association or dissociation of Tom70 with the TOM complex are elusive. To explore a possible role of Tom70 phosphorylation for Lam6-TOM supercomplex formation, we expressed His-tagged versions of our phosphomimetic Tom70 variants in *tom70/71Δ* yeast and isolated crude mitochondrial fractions. After digitonin solubilization, we isolated Tom70 from these fractions and examined the presence of co-precipitated TOM subunits (Fig. 3 H). We found that major components of the TOM complex, Tom40, Tom20, and Tom22, were less abundant in the complex isolated via Tom70_S174E_ compared to Tom70_S174A_, indicating that phosphorylation of Tom70 mitigates its interaction with the TOM complex.

To mechanistically understand how the phosphorylation of Tom70 S174 affects its interactions with Lam6 and TOM we examined its effect on the tertiary structure of Tom70. Yeast Tom70 can assume at least two different conformations; an open and a closed state, which are defined by different positioning of its N-terminal TPR domain (Kreimendahl and Rassow, 2020; Li et al., 2010; Li et al., 2009; Mills et al., 2009; Wu and Sha, 2006). Serine 174 is located within this TPR domain, which forms a dicarboxylate clamp that serves as a docking station for chaperones of the Hsp70/Hsp90 family (Young et al., 2003). To investigate if a conformational change could be mediated by phosphorylation of S174, we analyzed Tom70 using tryptophan fluorescence spectroscopy. The amplitude and wavelength of the emission maximum of a tryptophan residue in a protein depends on the polarity of its environment. Residues buried within a protein are in a more hydrophobic environment than residues that have greater access to the aqueous solvent which quenches emission (Ghisaidoobe and Chung, 2014). Tom70 naturally contains a tryptophan at position 124, which we exchanged to a phenylalanine to not interfere with the analysis. The resulting variant Tom70_W124F_ served as a control for the background fluorescence of Tom70. Using Tom70_W124F_ as a basis, we created several Tom70 variants by exchanging distinct phenylalanine residues in the vicinity of S174 with a tryptophan in either Tom70_S174A_ or phosphomimetic Tom70_S174E_ (Fig. 3 I). We separately purified the resulting Tom70 variants from *E. coli* and recorded their fluorescence emission spectra (Fig. 3 J, S4 A). While the Tom70 variants F565W and F584W showed similar spectra, the variants F182W and F524W showed a 60% and 30% increase in amplitude, respectively, when serine 174 was exchanged for an alanine. The tryptophan residues at position 182 and 524 were thus located in a more hydrophilic environment in the Tom70_S174E_ variant when compared to Tom70_S174A_. This result indicates a structural change that moves both amino acids out of the hydrophobic core of the protein, thereby exposing them to a more hydrophilic environment. We therefore propose a model, in which phosphorylation of S174 causes the N-terminal domain of Tom70 to swing out of the suprahelical structure of the receptor, which suggests a potential mechanism by which Tom70 could be transferred to its open state (Fig. 3 K).

Our findings indicate that phosphorylation of Tom70 S174 does not only regulate its interaction with Lam6 in the ER but also the extent to which Tom70 is able to associate with the TOM complex. Thus, the phosphorylation of Tom70 acts as a master off-switch for the formation of a Lam6-TOM supercomplex in response to the metabolic state of the cell.

### Lam6-Tom70-mediated contact sites regulate mitochondrial respiratory function

Lam6 contains a StART sterol binding domain and was shown to induce the formation of sterol-enriched vacuolar membrane domains at ER-vacuole contact sites (Gatta et al., 2015; Murley et al., 2015; Murley et al., 2017). However, if Lam6 modulates mitochondrial sterol content is unclear. To determine whether Lam6 modulates levels of mitochondrial ergosterol, the predominant sterol in yeast, we ectopically overexpressed Lam6 in yeast cells, isolated the mitochondrial fraction, extracted and saponified the lipids and subsequently separated mitochondrial sterols using thin layer chromatography (Fig. 4 A). We found that mitochondria from cells over-expressing Lam6 contained significantly more ergosterol, suggesting that Lam6 mediates the transfer of sterols from the ER to mitochondria (Fig. 4 B). Increased mitochondrial sterol was previously shown to reduce mitochondrial function by impeding the assembly of respiratory supercomplexes (Solsona-Vilarrasa et al., 2019). We therefore tested if the presence of Lam6 impacts mitochondrial respiration. To this end, we measured the oxygen consumption rate (OCR) of WT yeast, or yeast lacking either Lam5/6 or Tom70/71 (Fig. 4 C-E). We found that compared to WT yeast, cells lacking Tom70/71 showed an overall lower oxygen consumption, consistent with the role of Tom70/71 in mitochondrial biogenesis (Fig. 4 C, D). In contrast, yeast lacking Lam5/6 showed a 2-fold increase in basal respiration and a 60% increase in maximal respiration (Fig. 4 C-E). When the cells were grown on galactose, a respiration-inducing carbon source, yeast lacking Lam5/6 showed a similar increase in basal respiration compared to WT cells, however, we observed no difference between basal and maximal respiration, which may indicate that the loss of Lam5/6 allows for maximal respiration when oxidative phosphorylation is the main source for energy production (Fig. 4 F-H).

**Fig. 4:**
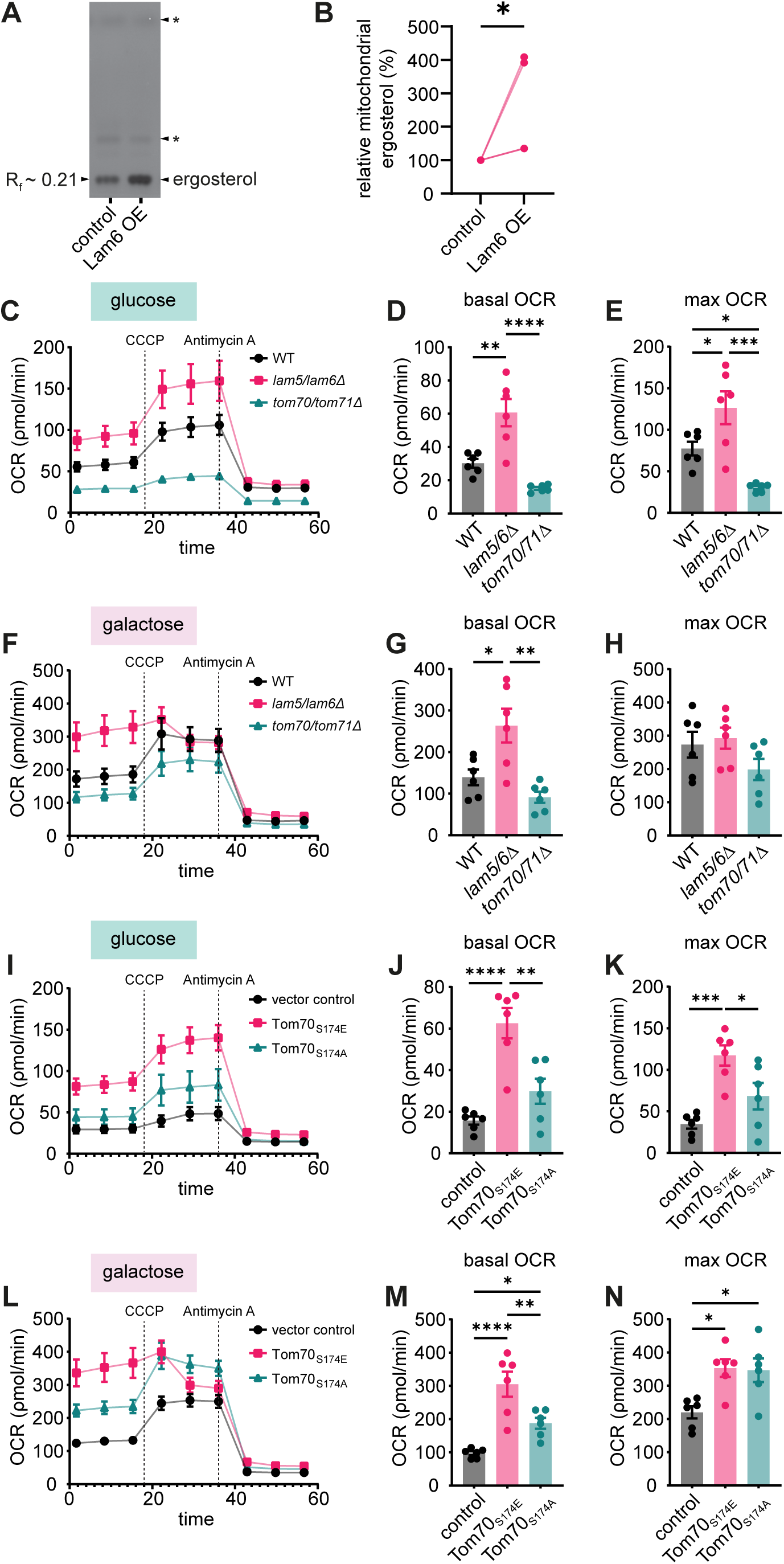
Lam6-Tom70 contacts regulate mitochondrial ergosterol and respiratory function. **(A)** Alkaline-resistant lipids were isolated from crude mitochondrial fractions of WT yeast transformed with an empty vector (control) or cells overexpressing Lam6 (OE), separated by TLC and visualized by staining with p-anisaldehyde reagent. The ergosterol signal (R_f_ ≈ 0.21) was identified using an ergosterol standard. Asterisks indicate other sterol species. **(B)** Quantification of ergosterol isolated from control or Lam6 OE crude mitochondrial fractions (n = 4; *: p < 0.05). **(C-E)**, Oxygen consumption rate (OCR) traces of WT, *lam5*/*lam6Δ* and *tom70*/*tom71Δ* yeast grown in glucose. Basal OCR was measured for 18 min before addition of the mitochondrial uncoupler CCCP for induction of maximal OCR. The complex III inhibitor Antimycin A was added after 36 min for measurement of background OCR (n = 6, error bars show SEM; (D) ****: p < 0.0001, **: p = 0.0016; (E) ***: p = 0.002, *: p < 0.05; one-way ANOVA). **(F-H),** OCR traces, basal and maximal respiration of WT, *lam5*/*lam6Δ* and *tom70*/*tom71Δ* cells grown in galactose analogous to (C-E) (n = 6, error bars show SEM; (G) **: p = 0.0012, *: p < 0.05; one-way ANOVA). **(I-K)**, Oxygen consumption rate (OCR) traces of *tom70*/*tom71Δ* cells transformed with empty vector (control) or expressing either Tom70_S174A_ or Tom70_S174E_ grown in glucose. Basal OCR was measured for 18 min before addition of the mitochondrial uncoupler CCCP for induction of maximal OCR. The complex III inhibitor Antimycin A was added after 36 min for measurement of background OCR (n = 6, error bars show SEM; (J) ****: p < 0.0001, ** p < 0.005; (K) ***: p = 0.0005, *: p < 0.05; one-way ANOVA). **(L-N)** OCR traces, basal and maximal respiration of *tom70*/*tom71Δ* cells transformed with empty vector (control) or expressing either Tom70_S174A_ or Tom70_S174E_ grown in galactose analogous to (I-K) (n = 6, error bars show SEM; ****: p < 0.0001, ** p = 0.0091, *: p < 0.05; one-way ANOVA).

To test if the increase in mitochondrial oxygen consumption of *lam5/6Δ* yeast was due to the lack of tether formation between Lam6 and Tom70, we measured the OCR of *tom70/71Δ* yeast expressing either Tom70_S174A_, Tom70_S174E_ or yeast transformed with the empty vector (Fig. 4 I-N). We found that yeast expressing the phosphomimetic variant Tom70_S174E_, which shows impeded binding to Lam6, showed a 2-fold increase in basal respiration and a 70% increase in maximal respiration compared to yeast expressing tether-promoting Tom70_S174A_ when grown on glucose (Fig. 4 I-K). Analogous to the results obtained with cells lacking Lam5/6, Tom70_S174E_ expressing cells showed a 60% increase in basal respiration, but similar maximal respiration compared to cells expressing Tom70_S174A_ (Fig 4 L-N). These findings suggest that the increased mitochondrial respiration of *lam5/6Δ* yeast is caused by a lack of Lam6-Tom70 tether formation.

Taken together, our data suggest a model according to which during growth on glucose, Tom70 is phosphorylated, which mitigates its interaction with Lam6 in the ER-membrane. In contrast, after a metabolic shift towards respiratory growth, Lam6 binds to unphosphorylated Tom70 to increase mitochondrial sterol and dampen mitochondrial respiration, potentially to balance energy generation through oxidative phosphorylation and excessive production of mitochondrial ROS.

## DISCUSSION

Organelle contact sites are crucial interaction interfaces for the execution of a myriad of cellular processes, however, how they are regulated in response to metabolic cues is often enigmatic. Here, we show that the phosphorylation of Tom70 is a metabolic regulator of ER-mitochondria contact sites and mitochondrial function.

Previous studies have shown that Lam6 does not only bind Tom70 on the mitochondrial outer membrane but also mediates contacts between the ER and the vacuole by interacting with the vacuolar protein Vac8 (Elbaz-Alon et al., 2015; Murley et al., 2015). The cellular signals that determine the localization of Lam6 to either contact site were not known. We found that the cellular distribution of Lam6 was dependent on the metabolic state of the yeast cell: during high glucose availability Lam6 localized mainly to the vacuole, whereas during growth on a non-fermentable carbon source Lam6 was predominantly found at mitochondria. On a molecular level, this regulation is mediated by phosphorylation of Tom70 at its serine 174 by the protein kinase A (PKA). Expressing a phosphomimetic variant of Tom70, we observed a shift of the majority of Lam6 to the vacuole, which indicates that the phosphorylation state of Tom70 determines the cellular distribution of Lam6. A previous screen for proteins mediating the formation of mitochondria-nucleus contact sites in yeast identified the protein Cnm1 as an additional tethering partner of Tom70 at the nuclear membrane (Eisenberg-Bord et al., 2021). Interestingly, this screen was performed in the presence of glucose, raising the possibility that during fermentation, when the formation of Lam6-Tom70 tether is downregulated by phosphorylation, Tom70 may preferably form contacts with Cnm1 on the nuclear membrane while Lam6 interacts with Vac8 on the vacuolar membrane.

In addition to the interaction with Lam6 at the ER membrane, we found that the phosphorylation of Tom70 regulates its association with the TOM complex in the mitochondrial outer membrane. These two interactions are not separate but lead to the formation of an ER-mitochondria-spanning Lam6-TOM supercomplex. It is well established that Tom70 and the TOM complex interact dynamically, however, the signals that regulate their association remained elusive (Araiso et al., 2019; Dekker et al., 1998; Su et al., 2022; Tucker and Park, 2019). Our study revealed a mechanism for the regulation of Tom70-TOM interaction in response to a metabolic shift towards respiratory growth. The regulation of Tom70-TOM association by phosphorylation seems to be functionally conserved from yeast to humans: the kinase DYRK1A phosphorylates human TOM70 at its serine 91 in proximity to the OMM surface which interestingly does not prevent but promote its association with the TOM complex (Walter et al., 2021).

But how is this regulation conveyed on a structural level? Based on the configurational disparities of the crystal structures of yeast Tom70 and its paralog Tom71, it was proposed that Tom70 can exist in two different conformations: an open and a closed state (Li et al., 2010; Li et al., 2009; Mills et al., 2009; Wu and Sha, 2006). In the open state, the N-terminal clamp-type TPR domain of Tom70/71, which mediates the recognition of Hsp70/Hsp90 chaperones by binding their C-terminal EEVD motif, is positioned outside of the suprahelical structure of the receptor (Li et al., 2010; Li et al., 2009; Young et al., 2003). Previous studies suggest that a short C-terminal peptide of Hsp70/Hsp90 (including its EEVD motif) can lock Tom70/71 in the open state (Li et al., 2009). Our findings do not contradict this model but add the possibility, that phosphorylation of S174 within the clamp domain of Tom70 could likewise stabilize the receptor in its open state and thereby prevent the binding of Lam6. Phosphorylation-induced conformational changes of Tom70 may explain its diminished interaction with two entirely different interaction partners, Lam6 in the ER membrane and the mitochondrial TOM complex in the OMM.

Our data further suggest that the presence of Lam6 at the TOM complex does not impede mitochondrial biogenesis. This is in line with the finding that ERMES and the Lam6-Tom70 complex represent two parallel and redundant systems that can both support trafficking of a subset of mistargeted proteins from the ER to mitochondria (Koch et al., 2024). However, we found that the formation of the Lam6-Tom70 tether acts as a molecular break to dampen mitochondrial function. But how does the Lam6-Tom70 tether impede respiratory function independently of mitochondrial biogenesis? Lam6 is a sterol transporter and was shown to induce ergosterol-rich domains in the yeast vacuole membrane (Murley et al., 2015; Murley et al., 2017). We found that mitochondria of cells overexpressing Lam6 showed elevated ergosterol levels, suggesting that Lam6 mediates trafficking of ergosterol to the mitochondria. Increased mitochondrial cholesterol levels were shown to impair oxidative phosphorylation of mouse liver mitochondria by disrupting respiratory supercomplex assembly (Solsona-Vilarrasa et al., 2019). Our data show that loss of Lam6, or expression of a phosphomimetic Tom70 variant incapable of forming a tether, increased mitochondrial respiration, suggesting that Lam6-mediated sterol transport to the mitochondria is a means to regulate mitochondrial function. Our findings are in line with a recent study which found that separate deletions of yeast Lam5 or Lam6 lead to higher mitochondrial oxygen consumption (Fenech et al., 2025). Similarly to yeast Lam6, its human ortholog, GRAMD1C, binds TOM70, however, this interaction was shown to be a negative regulator of mitochondrial cholesterol levels and bioenergetics (Ng et al., 2022). This raises the possibility that different GRAM proteins mediate bidirectional sterol trafficking, indicating a complex regulation of MERCS to modulate mitochondrial sterol content and function.

## MATERIALS & METHODS

### Plasmid construction

Plasmids used in this study are listed in Table 1. DNA fragments were amplified using Phusion DNA polymerase (Thermo Scientific, USA) using standard PCR techniques or protocols modified for FastCloning (Li et al., 2011). For restriction enzyme cloning, ligations of restricted vector backbones and PCR fragments were carried out using T4 DNA ligase (Thermo Scientific, USA) prior to transformation into *E. coli* Top10 cells (Thermo Scientific, USA).

**Table 1:** List of plasmids used in this study.

| **Plasmids** | **Source** |
|---|---|
| pRS416-GFP<sub>1-10</sub>-Lam6 | This study |
| pRS415-Tom70-FLAG-GFP<sub>11</sub> | This study |
| pRS415-Tom20-FLAG-GFP<sub>11</sub> | This study |
| pRS415-GFP<sub>11</sub>-FLAG-Tom5 | This study |
| pRS415-GFP<sub>11</sub>-FLAG-Tom22 | This study |
| pUG35-Lam6-GFP | This study |
| pET10N-Tom70(38-617)-His<sub>10</sub> | This study |
| pET10N-Tom70(38-617)_S174A-His<sub>10</sub> | This study |
| pET10N-Tom70(38-617)_S174E-His<sub>10</sub> | This study |
| pPC97-Tom70(1-618)_S174A | This study |
| pPC97-Tom70(1-618)_S174E | This study |
| pRS416-Tom70(1-618)_S174A | This study |
| pRS416-Tom70(1-618)_S174E | This study |
| pRS416-Tom70(1-618)_S174A-His<sub>10</sub> | This study |
| pRS416-Tom70(1-618)_S174E-His<sub>10</sub> | This study |
| pET10N-His-Tom70(38-617)_W124F | This study |
| pET10N-His<sub>-</sub>Tom70(38-617)_W124F_S174A_F182W | This study |
| pET10N-His-Tom70(38-617)_W124F_S174A_F524W | This study |
| pET10N-His-Tom70(38-617)_W124F_S174A_F565W | This study |
| pET10N-His-Tom70(38-617)_W124F_S174A_F584W | This study |
| pET10N-His-Tom70(38-617)_W124F_S174E_F182W | This study |
| pET10N-His-Tom70(38-617)_W124F_S174E_F524W | This study |
| pET10N-His-Tom70(38-617)_W124F_S174E_F565W | This study |
| pET10N-His-Tom70(38-617)_W124F_S174E_F584W | This study |
| pYES2-Ugo1 | (Kreimendahl et al., 2020) |
| pGEM-11zf(+)-Atp25 | This study |
| pGEM-3-Su9(1-69)-DHFR | (Pfanner et al., 1987) |
| pGEM-11zf(+)-AAC2 | This study |
| pGEM-3-Oxa1 | This study |
| pUG35-AAC2-GFP | (Kreimendahl et al., 2020) |
| pUG35-Ugo1-GFP | (Kreimendahl et al., 2020) |
| pYES2 | Thermo Fisher |
| pYES2-Lam6-His<sub>10</sub> | This study |
| pUG36-GFP-Lam6 | This study |
| pPC87-Kar2(1-45)-mScarlet-HDEL | This study |
| pPC88-CoxIV(1-22)-mTagBFP2 | This study |

Split GFP reporters were constructed by seamless cloning according to Kakimoto et al. (2018) (Kakimoto et al., 2018). For split GFP constructs fused to GFP β-strand 11 (GFP_11_), a FLAG tag was inserted between GFP_11_ and the protein of interested to allow for assessment of expression levels via immunoblotting using a FLAG antibody (Thermo Scientific, USA). Expression of constructs fused to GFP β-strand 1-10 (GFP_1-10_) was tested using either a GFP antibody (Thermo Scientific, USA) or a GST-GFP antibody (homemade).

### Yeast strains

*Saccharomyces cerevisiae* strains used in this study are listed in Table 2. Strains were cultured on YPD medium (2 % [w/v] glucose, 2 % [w/v] peptone, 1 % [w/v] yeast extract), YPG medium (3 % [w/v] glycerol, 2 % [w/v] peptone, 1 % [w/v] yeast extract) or synthetic medium (SD: 2 % [w/v] glucose, 0.5 % [w/v] ammonium sulfate, 0.17 % yeast nitrogen base - AA/-ammonium sulfate, 1 % [v/v] 100× AA-Mix, pH = 6; SGly: 3% [w/v] glycerol, 0.5 % [w/v] ammonium sulfate, 0.17 % yeast nitrogen base -AA/-ammonium sulfate, 1 % [v/v] 100× AA-Mix, pH = 6; OE: 3 % [w/v] glycerol, 2 % [v/v] ethanol, 0.5 % [w/v], ammonium sulfate, 0.1% [w/v] glucose, 0.17 % yeast nitrogen base -AA/-ammonium sulfate, 1 % [v/v] 100× AA-Mix, pH = 6) unless indicated otherwise. GAL1 promotor-controlled gene expression was achieved by addition of 2 % [v/v] autoclaved galactose to the media. Single deletion mutants were ordered from EUROSCARF (Frankfurt, Germany). Yeast cells were transformed using the LiAc method and double deletion strains were created by homologous recombination (Janke et al., 2004).

**Table 2:**
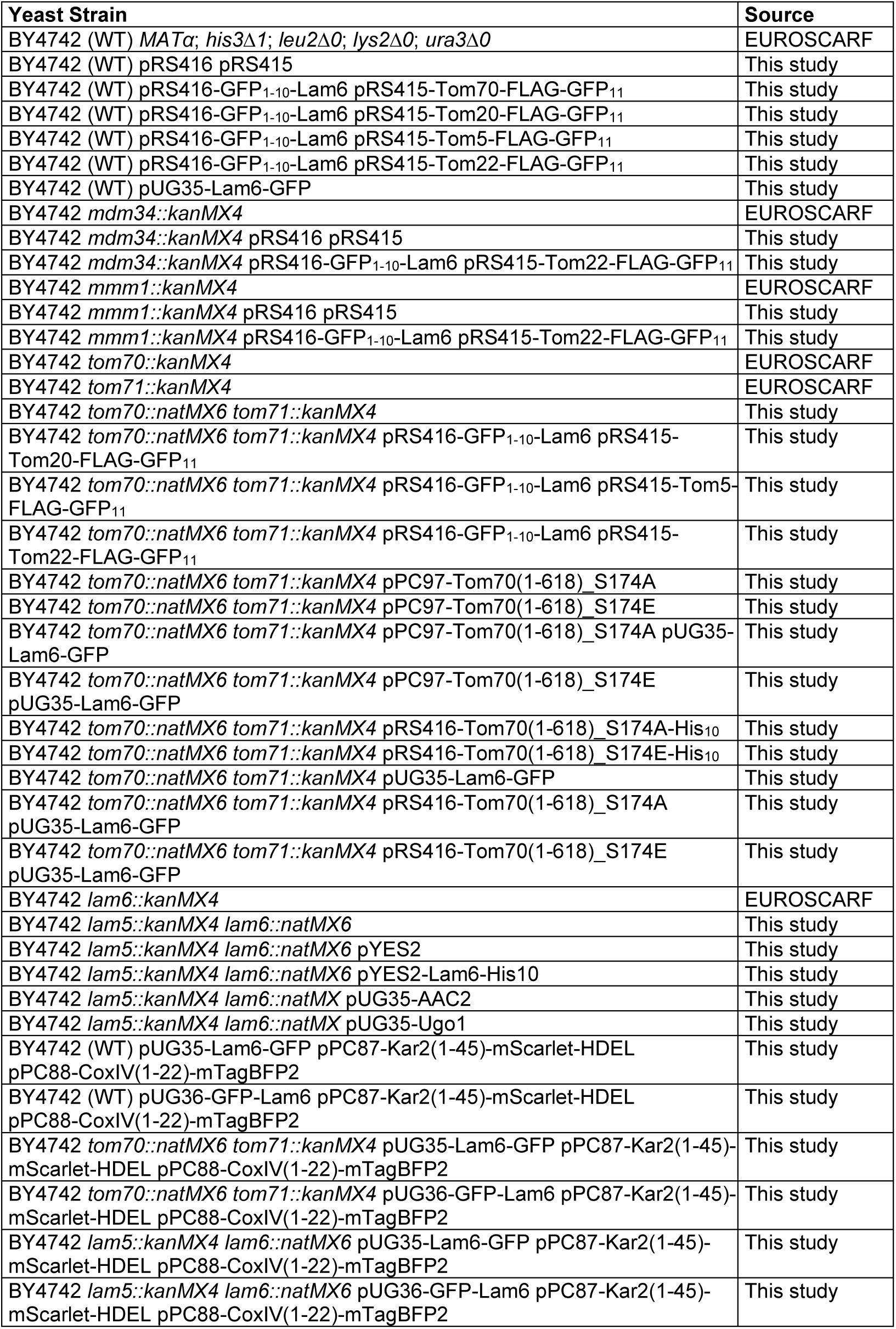
List of *Saccharomyces cerevisiae* strains used in this study.

| **Yeast Strain** | **Source** |
|---|---|
| BY4742 (WT) *MATα*; *his3Δ1*; *leu2Δ0*; *lys2Δ0*; *ura3Δ0* | EUROSCARF |
| BY4742 (WT) pRS416 pRS415 | This study |
| BY4742 (WT) pRS416-GFP<sub>1-10</sub>-Lam6 pRS415-Tom70-FLAG-GFP<sub>11</sub> | This study |
| BY4742 (WT) pRS416-GFP<sub>1-10</sub>-Lam6 pRS415-Tom20-FLAG-GFP<sub>11</sub> | This study |
| BY4742 (WT) pRS416-GFP<sub>1-10</sub>-Lam6 pRS415-Tom5-FLAG-GFP<sub>11</sub> | This study |
| BY4742 (WT) pRS416-GFP<sub>1-10</sub>-Lam6 pRS415-Tom22-FLAG-GFP<sub>11</sub> | This study |
| BY4742 (WT) pUG35-Lam6-GFP | This study |
| BY4742 *mdm34::kanMX4* | EUROSCARF |
| BY4742 *mdm34::kanMX4* pRS416 pRS415 | This study |
| BY4742 *mdm34::kanMX4* pRS416-GFP<sub>1-10</sub>-Lam6 pRS415-Tom22-FLAG-GFP<sub>11</sub> | This study |
| BY4742 *mmm1::kanMX4* | EUROSCARF |
| BY4742 *mmm1::kanMX4* pRS416 pRS415 | This study |
| BY4742 *mmm1::kanMX4* pRS416-GFP<sub>1-10</sub>-Lam6 pRS415-Tom22-FLAG-GFP<sub>11</sub> | This study |
| BY4742 *tom70::kanMX4* | EUROSCARF |
| BY4742 *tom71::kanMX4* | EUROSCARF |
| BY4742 *tom70::natMX6 tom71::kanMX4* | This study |
| BY4742 *tom70::natMX6 tom71::kanMX4* pRS416-GFP<sub>1-10</sub>-Lam6 pRS415-Tom20-FLAG-GFP<sub>11</sub> | This study |
| BY4742 *tom70::natMX6 tom71::kanMX4* pRS416-GFP<sub>1-10</sub>-Lam6 pRS415-Tom5-FLAG-GFP<sub>11</sub> | This study |
| BY4742 *tom70::natMX6 tom71::kanMX4* pRS416-GFP<sub>1-10</sub>-Lam6 pRS415-Tom22-FLAG-GFP<sub>11</sub> | This study |
| BY4742 *tom70::natMX6 tom71::kanMX4* pPC97-Tom70(1-618)_S174A | This study |
| BY4742 *tom70::natMX6 tom71::kanMX4* pPC97-Tom70(1-618)_S174E | This study |
| BY4742 *tom70::natMX6 tom71::kanMX4* pPC97-Tom70(1-618)_S174A pUG35-Lam6-GFP | This study |
| BY4742 *tom70::natMX6 tom71::kanMX4* pPC97-Tom70(1-618)_S174E pUG35-Lam6-GFP | This study |
| BY4742 *tom70::natMX6 tom71::kanMX4* pRS416-Tom70(1-618)_S174A-His<sub>10</sub> | This study |
| BY4742 *tom70::natMX6 tom71::kanMX4* pRS416-Tom70(1-618)_S174E-His<sub>10</sub> | This study |
| BY4742 *tom70::natMX6 tom71::kanMX4* pUG35-Lam6-GFP | This study |
| BY4742 *tom70::natMX6 tom71::kanMX4* pRS416-Tom70(1-618)_S174A pUG35-Lam6-GFP | This study |
| BY4742 *tom70::natMX6 tom71::kanMX4* pRS416-Tom70(1-618)_S174E pUG35-Lam6-GFP | This study |
| BY4742 *lam6::kanMX4* | EUROSCARF |
| BY4742 *lam5::kanMX4 lam6::natMX6* | This study |
| BY4742 *lam5::kanMX4 lam6::natMX6* pYES2 | This study |
| BY4742 *lam5::kanMX4 lam6::natMX6* pYES2-Lam6-His10 | This study |
| BY4742 *lam5::kanMX4 lam6::natMX* pUG35-AAC2 | This study |
| BY4742 *lam5::kanMX4 lam6::natMX* pUG35-Ugo1 | This study |
| BY4742 (WT) pUG35-Lam6-GFP pPC87-Kar2(1-45)-mScarlet-HDEL pPC88-CoxIV(1-22)-mTagBFP2 | This study |
| BY4742 (WT) pUG36-GFP-Lam6 pPC87-Kar2(1-45)-mScarlet-HDEL pPC88-CoxIV(1-22)-mTagBFP2 | This study |
| BY4742 *tom70::natMX6 tom71::kanMX4* pUG35-Lam6-GFP pPC87-Kar2(1-45)-mScarlet-HDEL pPC88-CoxIV(1-22)-mTagBFP2 | This study |
| BY4742 *tom70::natMX6 tom71::kanMX4* pUG36-GFP-Lam6 pPC87-Kar2(1-45)-mScarlet-HDEL pPC88-CoxIV(1-22)-mTagBFP2 | This study |
| BY4742 *lam5::kanMX4 lam6::natMX6* pUG35-Lam6-GFP pPC87-Kar2(1-45)-mScarlet-HDEL pPC88-CoxIV(1-22)-mTagBFP2 | This study |
| BY4742 *lam5::kanMX4 lam6::natMX6* pUG36-GFP-Lam6 pPC87-Kar2(1-45)-mScarlet-HDEL pPC88-CoxIV(1-22)-mTagBFP2 | This study |

**Table 3:** List of antibodies used in this study.

| **Antibody** | **Source** |
|---|---|
| αTom20 (rabbit anti-yeast) | Prof. Nikolaus Pfanner |
| αTom22 (rabbit anti-yeast) | Prof. Nikolaus Pfanner |
| αTom40 (rabbit anti-yeast) | Prof. Nikolaus Pfanner |
| αTom70 (rabbit anti-yeast) | Prof. Nikolaus Pfanner |
| αPorin (rabbit anti-yeast) | Prof. Ralf Erdmann |
| αKar2 (rabbit anti-yeast) | Prof. Ralf Erdmann |
| αSsc1 (rabbit anti-yeast) | Prof. Nikolaus Pfanner |
| αSam35 (rabbit anti-yeast) | Prof. Nikolaus Pfanner |
| αMic10 (rabbit anti-yeast) | Prof. Nikolaus Pfanner |
| αMdm12 (rabbit anti-yeast) | Prof. Nikolaus Pfanner |
| αAAC (rabbit anti-yeast) | homemade |
| αGST-GFP (rabbit anti-yeast) | Prof. Ralf Erdmann |
| αHis (mouse) | Thermo Fisher |
| aPgk1 (mouse anti-yeast) | Thermo Fisher |
| IRdye 680 RD goat anti-rabbit | LI COR |
| IRdye 680 RD goat anti-mouse | LI COR |
| IRdye 800 CW goat anti-mouse | LI COR |

### Microscopy of yeast

Unless indicated otherwise, yeast cells were imaged live in the early exponential phase using an Axioplan 2 imaging microscope (Zeiss, Germany) with an α-Plan Fluar 100×/1.45 objective under oil immersion. Images were obtained with the appropriate filter set and an AxioCam MRm camera (Zeiss, Germany) using the software AxioVision 4.6.3. (Zeiss, Germany) and ZEN Blue (Zeiss, Germany). Mitochondria were labeled with mitotracker orange CMTMRos (Thermo Scientific, USA) for 30 min at 30 °C following the manufacturer’s recommendations. Yeast vacuoles were labeled in the presence of 8 µM FM4-64 (Thermo Scientific, USA) for 30 min at 30 °C. To remove superfluous dye, the cells were harvested, resuspended in fresh media, and incubated for 30 min at 30 °C under gentle shaking before washing three times with fresh media.

### Isolation of mitochondrial fractions

Isolation of crude mitochondrial fractions from yeast strains was performed following the procedures essentially as described in (Kreimendahl et al., 2020). Using transformed yeast cells from agar plates to inoculate SD media (2 % [w/v] glucose, 0.5 % [w/v] ammonium sulfate, 0.17 % yeast nitrogen base -AA/-ammonium sulfate, 1 % [v/v] 100× AA-Mix, pH = 6), a 50 mL starter culture was inoculated and grown overnight at 30 °C while shaking at 150 rpm. From this culture, 20 mL SD medium were inoculated to an OD_600_ = 0.1 and grown for 16 h at 30 °C while shaking at 150 rpm. The following day, the 20 mL cultures were added to 180 mL SD medium and grown overnight at 30 °C while shaking at 150 rpm. On the following day, the 200 mL cultures were added to 800 mL of OE medium (0.1 % [w/v] glucose, 0.5 % [w/v] ammonium sulfate, 0.17 % yeast nitrogen base -AA/-ammonium sulfate, 3 % [v/v] glycerol, 2 % [v/v] ethanol (added to sterile medium before inoculation) 1 % [v/v] 100× AA-Mix, pH = 6) to a final volume of 1 L and grown at 30 °C while shaking at 150 rpm. In case of expression of proteins encoded on plasmids under control of a GAL1 promoter, expression was induced after 16 h by addition of 40 % [w/v] sterile galactose solution to a final concentration of 2 % [v/v]. The cells were then grown at 30 °C for another 1-4 h depending according to the optimal expression duration of the protein of interest. Cells were harvested by centrifugation for 5 min at 3,000 ×g at room temperature. Excess medium was removed by resuspension of the cells in distilled water and subsequent centrifugation. Starting with a culture of a total volume of 6 L, about 30-50 g of yeast cells (wet weight) were obtained. The cell pellet was resuspended in 1 mL Tris/DTT buffer (100 mM Tris-H_2_SO_4_, pH = 9.4; 10 mM dithiothreitol) per 0.5 g wet weight of cells and incubated for 30 min at 30 °C under gentle shaking. The cells were sedimented by centrifugation for 5 min at 3,000 ×g at 4 °C and washed in an appropriate volume of 1.2 M sorbitol, reisolated by centrifugation, and then suspended in 1 mL zymolyase buffer (1.2 M sorbitol, 20 mM KH_2_PO_4_, pH = 7.4) per 0.5 g of cells. The suspension was supplemented with 1.5 – 2 mg zymolyase (20T, from *Arthrobacter luteus*; Amsbio, 120491-1) per 1 g of cells, and incubated for 60 min at 30 °C under gentle shaking. The formation of spheroplasts by lysis of the yeast cell wall was monitored by measuring the OD_600_ before and after zymolyase treatment. Spheroplasts were sedimented by centrifugation for 5 min at 3,000 ×g at 4 °C, washed twice with 1.2 M sorbitol and resuspended in 1 mL cold homogenization buffer (0.6 M sorbitol, 10 mM Tris-HCl,1 mM EDTA, 0.5 % [w/v] BSA [fatty acid-free], pH = 7.4) per 0.5 g wet weight of cells. PMSF (phenylmethylsulfonyl fluoride) was added from a 200 mM stock (in 50 % [v/v] ethanol) to a final concentration of 1 mM. The spheroplasts were lysed by 10-20 strokes in a dounce homogenizer cooled on ice. Homogenized spheroplasts were centrifuged for 5 min at 4 °C, first at 2,000 ×g followed by a centrifugation for 5 min at 4 °C at 3,000 ×g. Sedimented cell debris was discarded and the mitochondria were isolated from the supernatant by centrifugation for 10 min at 15,000 ×g at 4 °C. To improve purity, the sedimented mitochondrial fraction was resuspended in cold SEM buffer (250 mM sucrose, 1 mM EDTA, 10 mM MOPS/KOH, pH = 7.2), 1 mM PMSF was added from a 200 mM stock, and the resuspended mitochondrial fraction was centrifuged for 5 min at 3,000 ×g at 4 °C. The sediment was discarded, and the mitochondrial fraction was again isolated from the supernatant by a final centrifugation for 10 min at 15,000 ×g at 4 °C. The mitochondrial fraction was resuspended in 10 μL SEM per 1 L of original yeast culture and the protein concentration was adjusted to 10 mg/mL by Bradford protein assay using BSA (bovine serum albumin) as a standard. The mitochondrial fraction was eventually aliquoted, frozen in liquid nitrogen and stored at -70 °C until use.

### Complex isolation from crude mitochondrial fractions

To isolate membrane protein complexes from mitochondrial fractions, 5 mg mitochondria were sedimented by centrifugation for 15 min at 20,000 ×g and 4° C. The supernatant was discarded, and the sediment was resuspended in solubilization buffer (20 mM Tris/HCl, 150 mM NaCl, 10 % [v/v] glycerol, 10 mM imidazole, 2 mM PMSF, 1 % [v/v] digitonin, pH = 7.4) supplemented with 1/1000 vol. of protease inhibitor stock solutions (5 mg/mL antipain, 2 mg/mL aprotinin, 0.35 mg/mL bestatin, 6 mg/mL chymostatin, 2.5 mg/mL leupeptin, 1 mg/mL pepstatin) to a final concentration of 1 mg/mL and incubated for 1 h at 4 °C on a rotary shaker. The solubilisate was clarified by centrifugation for 30 min at 20,000 ×g and 4 °C. 600 µL of Co-NTA agarose bead slurry (Thermo Scientific, USA) was sedimented by centrifugation for 1 min at 700 ×g and equilibrized by washing with 500 µL equilibration buffer (20 mM Tris/HCl, 150 mM NaCl, 10 % [v/v] glycerol, 10 mM imidazole, 2 mM PMSF). The beads were sedimented by centrifugation (1 min at 700 ×g), the supernatant was discarded and the clarified solubilisate was added and incubated on a rotary shaker overnight at 4 °C. The Co-NTA beads were sedimented by centrifugation for 5 min at 700 ×g and 4 °C and approximately 4 mL supernatant was removed. The Co-NTA beads were resuspended in the remaining supernatant and transferred to a to a Mobicol column (MoBiTec, Germany) and centrifuged for 1 min at 500 ×g and 4 °C. After washing the column bed five times with 500 µL washing buffer (20 mM Tris/HCl, 150 mM NaCl, 10 % [v/v] glycerol, 50 mM imidazole, 2 mM PMSF, 0.3 % [v/v] digitonin, pH = 7.4), 250 µL elution buffer (500 mM imidazole, 50 mM Tris/HCl, 2 % [w/v] SDS, 5 % [v/v] β-mercaptoethanol, 0.025 % [w/v] bromophenol blue, 10 % [v/v] glycerol) were added and the column was incubated for 5 min at 95 °C and shaking at 750 rpm. The eluate was collected by centrifugation for 1 min at 500 ×g and analyzed in comparison to samples drawn from the clarified solubilisate (“total”) and the supernatant after incubation with Co-NTA beads (“unbound”). Each sample was supplemented with 1/5 vol. of 5× Laemmli sample buffer (250 mM Tris/HCl, 10 % [w/v] SDS, 25 % [v/v] β-mercaptoethanol, 0.125 % [w/v] bromophenol blue, 50 % [v/v] glycerol), incubated for 5 min at 95 °C and analyzed by SDS-PAGE. Separated proteins were transferred to a nitrocellulose membrane by western blotting and the membrane was probed for the presence of specific proteins with the indicated antibodies.

### Import of radiolabeled proteins into isolated mitochondria

Proteins were radiolabeled by coupled transcription and translation in reticulocyte lysate (TNT Coupled Reticulocyte Lysate System, Promega, USA) in the presence of [^35^S]-methionine (added from a stock solution of 10 μCi/μL, SCM01/37, Hartmann Analytik, Germany) following manufacturer instructions. Reticulocyte lysate containing the radiolabeled precursor protein was clarified by centrifugation for 1 h at 20,000 ×g and 4 °C before use. Import of radiolabeled proteins was performed essentially as described previously (Kreimendahl et al., 2020). Reticulocyte lysate was incubated with isolated yeast mitochondria typically in volumes of 50 μL, containing 30 μg mitochondrial protein and 1 – 5 μL reticulocyte lysate in import buffer (10 mM MOPS, 250 mM sucrose, 80 mM KCl, 5 mM MgCl_2_, 2 mM KH_2_PO, 3 % [w/v] BSA, essentially acid free, pH = 7.2) supplemented with 2 mM ATP, 2 mM NADH, 5 mM creatine phosphate and 0.1 mg/mL creatine kinase. Samples were incubated for 10 min at 25 °C, subsequently cooled on ice and mitochondria were sedimented by centrifugation for 10 min at 14,000 ×g and 4 °C. Mitochondria were washed with 100 μL SEM buffer (250 mM sucrose, 1 mM EDTA, 10 mM MOPS/KOH, pH = 7.2), sedimented, and resuspended in sample buffer (50 mM Tris/HCl, 2 % [w/v] SDS, 5 % [v/v] β-mercaptoethanol, 0.025 % [w/v] bromophenol blue, 10 % [v/v] glycerol) followed by an incubation for 5 min at 95 °C. Proteins were separated by SDS-PAGE following standard procedures. Gels were dried and exposed to a phosphorimager screen.

To determine the amounts of protease-protected proteins in the import assays, mitochondria were incubated with 75 μg/mL proteinase K for 10 min at 4 °C. Proteolysis was stopped by addition of 2 mM PMSF (phenylmethylsulfonyl fluoride) and incubation for 5 min at 4 °C. To analyze binding of [^35^S]-labeled proteins to the outer surface of isolated mitochondria, both the reticulocyte lysate and the mitochondria were preincubated in parallel with apyrase (New England Biolabs, USA) at a final concentration of 25 U/mL for 20 min at 25 °C following the procedure published by Wiedemann et al. (2001) (Wiedemann et al., 2001).

### PKA-mediated phosphorylation of isolated mitochondria

Phosphorylation of isolated mitochondria was performed as described by Schmidt et al. (2011) (Schmidt et al., 2011). Briefly, isolated mitochondria were sedimented at 4 °C and 20,000 ×g for 5 min and resuspended in ST buffer (10 mM Tris/HCl, 250 mM sucrose, 2 mM MgCl_2_, 2 mM PMSF, pH = 7.2) to a mitochondrial protein concentration of 1 mg/mL. After the addition of PKA assay buffer (New England Biolabs, USA), 10 mM ATP, and 25 U/mg mitochondrial protein PKA (New England Biolabs, USA), samples were incubated for 30 min at 25 °C. Mitochondria were isolated (4 °C, 20,000 ×g, 10 min), and washed once with SEM buffer. PKA-pretreated mitochondria were subsequently used for binding studies.

### In vitro binding assay

To analyze the binding of proteins to the isolated cytosolic domain of yeast Tom70, an in vitro binding assay was performed (Brandherm et al., 2021; Brix et al., 1997). The purified cytosolic domain of Tom70 (amino acids 38-617) bound to Ni-NTA agarose beads (Protino, Macherey-Nagel, Germany) was washed three times with assay buffer (10 mM MOPS/KOH, 20 mM imidazole, 100 mM KCl; 1 % [w/v] BSA, essentially fatty acid free, pH = 7.2) prior to use. A mixture containing 50 pmol of purified Tom70 per 100 μL assay buffer was added to Mobicol columns (MoBiTec, Germany), and the reaction was started by addition of 7 % (v/v) reticulocyte lysate containing the [^35^S]-methionine-labeled protein. After incubation for 40 min at 30 ^◦^C while shaking at 750 rpm, the column bed was washed three times with assay buffer without BSA (10 mM MOPS/KOH, 20 mM imidazole, 100 mM KCl, pH = 7.2). Proteins were eluted by the addition of 300 μL elution buffer (20 mM Tris/HCl, 1 M imidazole, 500 mM NaCl, pH = 7.9), incubation or 3 min at 30 ^◦^C, and subsequent centrifugation at 250 ×g for 1 min. Eluates were precipitated and washed, following a standard trichloroacetic acid (TCA) precipitation protocol, and subjected to SDS-PAGE. Individual binding experiments were carried out with separate samples in individual columns, and internal standard samples (“Load”) were included in each experiment. Quantification of bound protein was performed using the software Aida Image Analyzer V.4.19 (Elysia-raytest, Germany). Unspecific binding was analyzed by incubation of radiolabeled proteins with Ni-NTA beads that had been incubated with *E. coli* lysate prior to the assay and unspecific binding values were subtracted from quantified binding values.

In case of pretreatment with PKA (New England Biolabs, USA) for phosphorylation of Tom70, 50 pmol (approx. 3.5 µg) of Ni-NTA-bound Tom70 (amino acids 38-617) per 100 µL reaction were incubated with 25 U/µL PKA in 1x PKA Buffer (New England Biolabs, USA) supplemented with 20 mM ATP for 30 min at 30 °C and shaking at 750 rpm. As control, Ni-NTA-bound Tom70 was incubated without the addition of PKA. Ni-NTA-bound Tom70 was washed 3 times with assay buffer before addition of the reticulocyte lysate containing radiolabeled proteins as described above.

### Purification of Tom70

For the isolation of Tom70 variants for subsequent tryptophan fluorescence analysis, the N-terminally His-tagged cytosolic domain of the receptor, His-Tom70_38–617_, was transformed into *E. coli* BL21(DE3) via pET10N plasmids. Expression was induced at OD_600_ = 0.6 with 0.5 mM IPTG for 22 h at 25 °C while shaking at 125 rpm. Cells were harvested at 6000 ×g for 5 min, frozen in liquid nitrogen and stored at -70 °C until further use. After thawing, the cells were resuspended in 10 mg/mL extraction buffer (20 mM Tris/HCl; 500 mM NaCl; 10 mM imidazole; 2 mM PMSF; protein inhibitors; pH = 7.9) supplemented with 4.5 U/mL DNase I and protease inhibitors and incubated for 30 min at 4 °C. Cells were lysed by four passages through an Emulsiflex C5 homogenizer (Avestin, Canada) and the lysate was cleared by centrifugation at 40 000 ×g for 45 min at 4 °C. Tom70 was isolated from the cell extract by affinity purification with HisTrap HP columns (Sigma-Aldrich, USA) using an ÄKTA Start system (Cytiva, USA). After washing the column bed with 10 volumes wash buffer (20 mM Tris/HCl; 500 mM NaCl; 40 mM imidazole pH = 7.9), bound proteins were eluted with elution buffer (20 mM Tris/HCl; 500 mM NaCl; 250 mM imidazole pH = 7.9). Tom70 containing fractions were pooled, concentrated using an Amicon 50 000 MWCO (Merck Millipore, USA) and further purified via size exclusion chromatography (SEC) in standard buffer (20 mM Tris/HCl; 150 mM NaCl; pH = 7.9) using an ÄKTA purifier system (Cytiva, USA) equipped with a Superose 12 10/300 GL column (GE Healthcare, USA). The purity of isolated Tom70 was confirmed by SDS-PAGE and Coomassie staining. The protein concentration of isolated Tom70 was determined by a standard Bradford assay using bovine serum albumin as a standard.

Isolation of small protein amounts for in vitro binding assays was performed with Ni-NTA beads (Protino, Macherey-Nagel, Germany) via the batch method. Equilibrated beads were added to extracts generated from small aliquots of *E. coli* BL21(DE3) cells expressing the His-tagged target protein and incubated for 1 h at 4 °C. After washing the beads five times with standard wash buffer (20 mM Tris/HCl; 150 mM NaCl; 40 mM imidazole) the protein concentration was determined and the beads were kept on ice until further use.

### Tryptophan fluorescence spectroscopy

Tryptophan fluorescence of isolated Tom70 variants was measured using a FP 8500 spectrofluorometer (Jasco) at 25 °C and 1.5 µM protein in 150 mM NaCl and 20 mM Tris/Base (pH = 7.2) under constant stirring at 800 rpm. Using an excitation wavelength of 295 nm, an emission spectrum was recorded between 302 – 400 nm for samples and buffer separately and the background fluorescence of the buffer was subtracted from the sample spectrum. To determine the intrinsic background fluorescence of Tom70, a purified tryptophan-less variant (Tom70_W124F_) was analyzed likewise.

### Super-resolution microscopy and quantification of ER-mitochondria contact sites

Super-resolved structured illumination microscopy (SR-SIM) of live yeast cultures was performed using an Elyra7 Lattice-SIM Super-Resolution microscope equipped with a 63× oil objective (Plan-Apochromat 63×/NA1.4) and the ZEN image acquisition software including the SIM^2^ upgrade (Zeiss, Germany). For quantification of ER-mitochondria contact sites, yeast cells expressing GFP_1-10_-Lam6 and Tom70-GFP_11_ were grown on glycerol until reaching the exponential phase, harvested, washed three times with PBS, resuspended in selection media either containing glucose (SD: 2 % [w/v] glucose, 0.5 % [w/v] ammonium sulfate, 0.17 % yeast nitrogen base -AA/-ammonium sulfate, 1 % [v/v] 100× AA-Mix, pH = 6) or glycerol (SGly: 3 % [w/v] glycerol, 0.5 % [w/v] ammonium sulfate, 0.17 % yeast nitrogen base -AA/-ammonium sulfate, 1 % [v/v] 100× AA-Mix, pH = 6) and incubated for another 2 h. Mitochondria were stained using mitotracker red (Thermo Scientific, USA) and cells were harvested and washed three times with the appropriate media before imaging stacks of 30-40 slices in glide mode. Fiji Labkit was used for automated segmentation. Image analysis and 3D surface reconstruction of mitochondria and contact sites was performed using the surface function of the Imaris 9.9.1 image analysis software (Bitplane AG, Switzerland). For comparability, the same automated segmentation was applied to all images of both conditions within one experiment. The ratio of contact site volume and mitochondria volume per cell (V_C_/V_M_) was calculated using Imaris based on surface models of mitochondria and ER-mitochondria contact sites formed after reconstitution of GFP_1-10_-Lam6 and Tom70-GFP_11_. Between two independent experiments, >180 cells were analyzed for each condition and statistical analysis was performed using a non-parametric Mann-Whitney U test.

### Yeast OCR Measurement

For the Seahorse Mito Stress Test, a Seahorse XFe96/XF Pro Cell Culture microplate (Agilent) was coated with 50 µL per well of a 0.1 mg/mL Poly-L-Lysin solution for 30 min at room temperature or overnight at 4 °C, before the coating reagent was aspirated and the plate was allowed to dry at room temperature for 2 h. One day prior to the experiment, selected yeast strains from fresh agar plates were incubated in defined liquid media – either SDGlu (or SDGlu –URA for auxotrophic strains) containing 0.17 % YNB (lacking amino acids and ammonium sulfate), 0.5 % ammonium sulfate, 1 % 100× oMM amino acid mix, 2% glucose or SDGal (or SDGal –URA) where 2 % galactose replaces glucose, adjusted to pH 6.0 with KOH – at 30 °C for 18 h with agitation (150 rpm). On the following day each well of the Seahorse XFe96/XF Pro Sensor Cartridge plate (Agilent) was filled with 200 µL XF Calibrant solution (Agilent). After immersing the cartridge sensors, the plate was equilibrated at 30 °C for 30 min while the XF Analyzer was set to the same temperature. Liquid cultures were inoculated to an OD_600_ of 0.3 in the respective SD medium and incubated for 2.5 h at 30 °C. Cells were harvested by centrifugation (3,000× g, 5 min, RT), washed with the respective SD medium, and diluted to an OD_600_ of 0.1. Compound solutions were prepared by dilution of a 10 mM CCCP stock and a 40 mM Antimycin A stock with SDGlu or SDGal. 175 µL of the cell suspension per well was dispensed into the coated 96-well plate, followed by a 30 min incubation at 30 °C. Compounds were loaded by pipetting 25 µL of the CCCP solution (320 µM) into Ports A and Antimycin A solution (22.5 µM) into Ports B. The XF sensor cartridge was placed onto the 96-well plate containing yeast cultures, loaded into the Seahorse XF Analyzer, calibrated for 40 min, and the measurement was initiated. Measurements of basal conditions, upon addition of 40 mM CCCP, and upon addition of 2.5 mM Antimycin A were sequentially taken for 18 min each, with three 3 min mixing and three 3 min measuring cycles per measurement sequence. Data was analyzed using Wave Pro (Agilent) and Graph Pad Prism 10.

### Mitochondrial ergosterol preparation and analysis by thin-layer chromatography

2 mg of isolated mitochondria (10 mg/mL in SEM buffer) were isolated (4 °C, 20000 ×g, 15 min) and resuspended in 100 µL Dulbecco’s PBS (Sigma-Aldrich, USA). A Folch-type extraction was performed by addition of 100 µL methanol (HPLC grade) and 200 µL CH_3_Cl (≥ 99 %, dried over molecular sieves), vortexing for 10 min and centrifugation (2 min, 1000 ×g). The lower organic phase was transferred to a fresh tube and the aqueous phase was re-extracted twice with 200 µL CH_3_Cl. Pooled organic phases were evaporated to dryness in a rotary vacuum concentrator (Christ). The obtained lipid film was saponified by addition of 200 µL methanolic KOH (2 M KOH in 90 % MeOH; 60 °C, 1 h, intermittent vortexing), cooled to room temperature, and extracted twice with 200 µL water and 200 µL n-hexane (5 min vortex, 1000 ×g, 2 min). Pooled hexane phases were washed twice with 1 mL water (5 min vortex, 1000 ×g, 2 min), dried to completeness, and resuspended in 100 µL CHCl₃:MeOH (1:1 [v/v]).

For TLC, 10 µL of each sample (in triplicate) and ergosterol standards (0.1, 0.5, 1.0, 2.5, 5.0 µg) were applied as 6 mm bands, 10 mm from the bottom, on 10×20 cm silica gel 60 F_254_ plates (Merck). Plates were developed in a pre-saturated chamber (30 min, lined with filter paper) using n-hexane:diethyl ether:acetic acid (70:30:1 [v/v/v]) to a migration distance of 8 cm, then air-dried. Sterols were visualized by submerging the plate for 10 s in freshly prepared p-anisaldehyde reagent (0.5 mL p-anisaldehyde, 10 mL glacial acetic acid, 1 mL concentrated H₂SO₄, diluted to 100 mL with EtOH), air-drying for 1 min, and heating at 110 °C for 10 min. Plates were scanned in transmission mode using a flatbed scanner (Epson Perfection V700, 600 dpi) and band intensities were quantified by densitometry using the software Aida Image Analyzer Ver. 4.19 (Raytest).

---

**Fig. S1:**
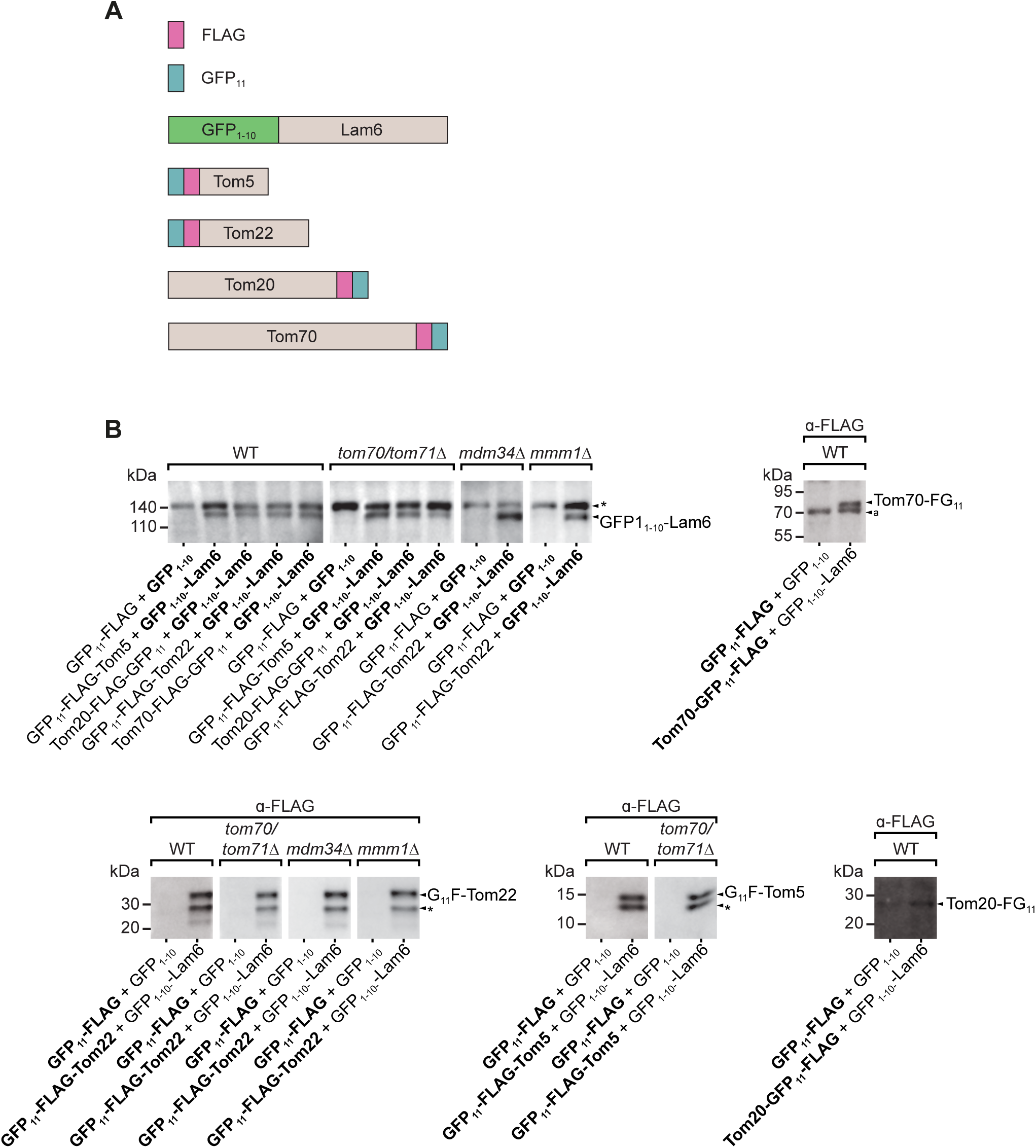
**(A)** Schematic representation of split GFP constructs used in this study. **(B)** Expression of split GFP constructs in the indicated yeast strains was confirmed by western blot analysis; * = non-specific signal.

**Fig. S2:**
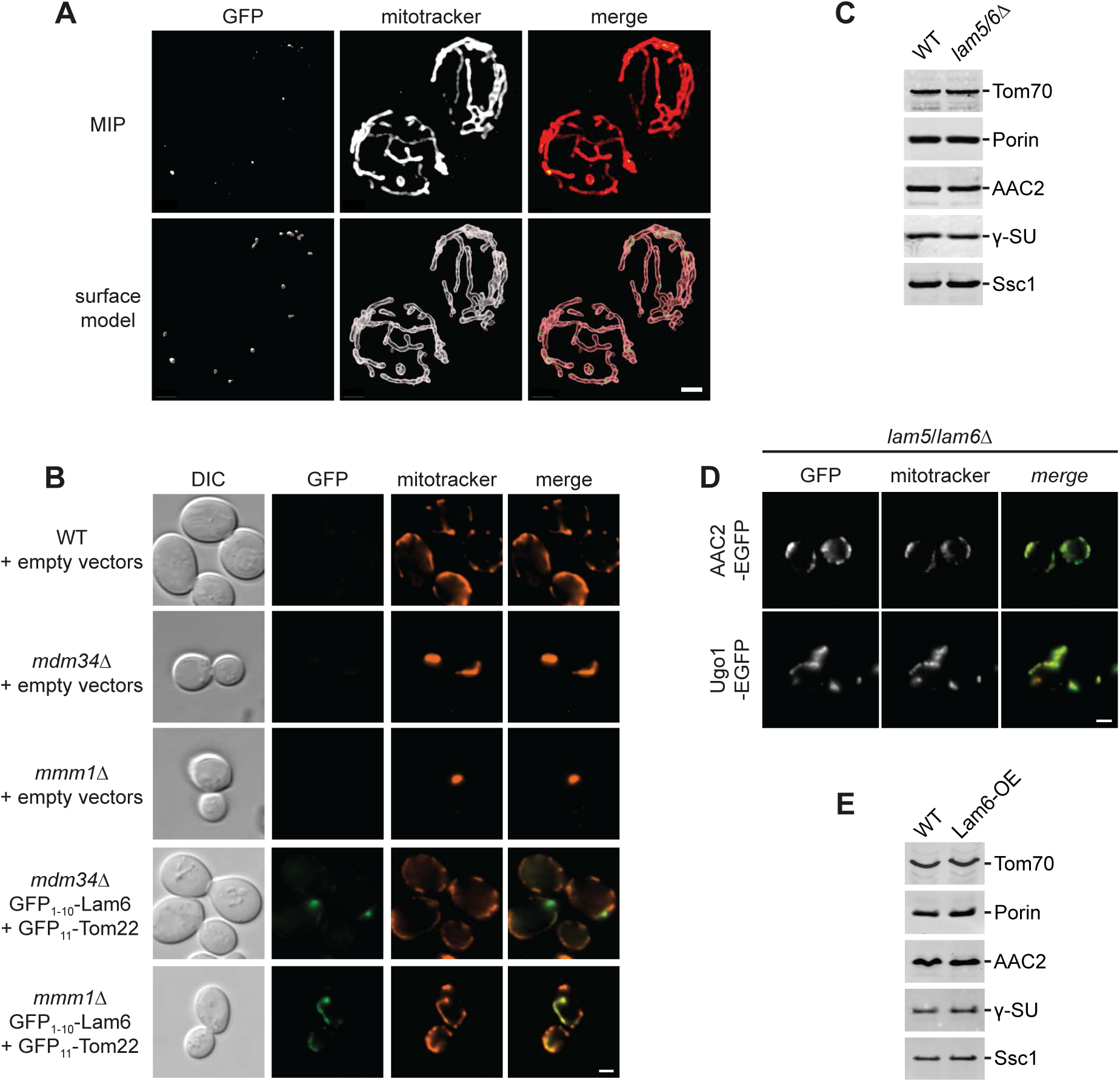
**(A)** SIM imaging and surface model of yeast cells expressing GFP_11_-Tom5 and GFP_1-10_-Lam6. MIP, maximum intensity projection. Scale bar is 2 µm. **(B)** Fluorescence imaging of live yeast lacking subunits of the ERMES complex and expressing GFP_1-10_-Lam6 and GFP_11_-Tom22. Scale bar is 2 µm. **(C)** Western blot analysis of protein abundance in mitochondrial fractions isolated from WT or *lam5/lam6Δ* yeast.; γ-SU, gamma subunit of the ATP synthase; Ssc1, import motor subunit (essential protein of the PAM complex). **(D)** Fluorescence microscopy analysis of the distribution of EGFP-labeled mitochondrial proteins in live yeast cells lacking Lam5/Lam6. Mitochondria were labeled with mitotracker orange and cells were imaged in the exponential phase. Scale bar is 2 µm. **(E)** Western blot analysis of protein abundance in mitochondrial fractions isolated from WT yeast or cells expressing Lam6 under control of the *GAL1* promoter.

**Fig. S3:**
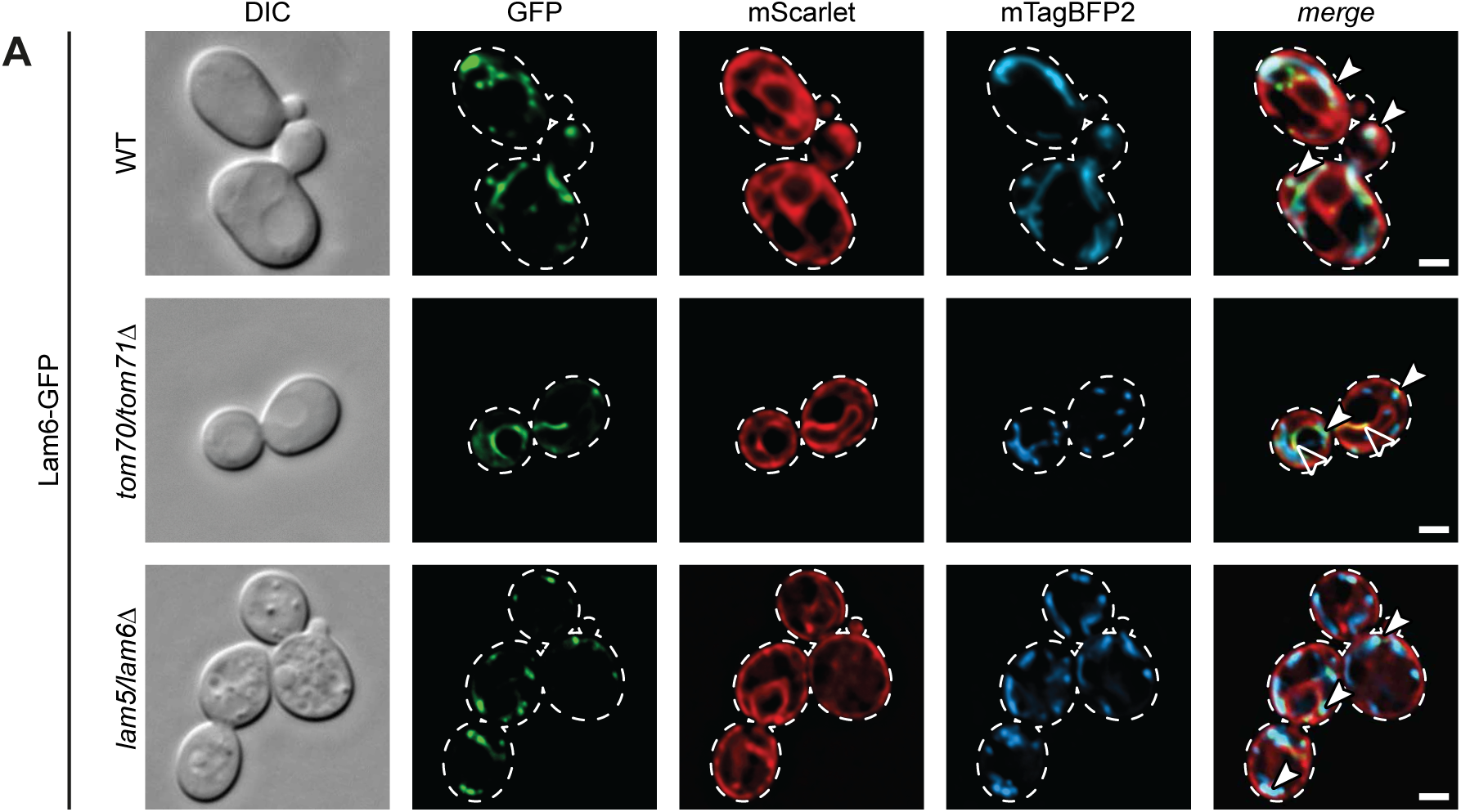
**(A)** Fluorescence imaging of Lam6-GFP expressing WT, *lam5*/*lam6Δ* and *tom70*/*tom71Δ* yeast strains. Co-expression of Kar(1-45)-mScarlet-HDEL and CoxIV(1-22)-mTagBFP2 were used for labeling the ER and mitochondria, respectively. Arrows indicate areas of co-localization and scale bars are 2 µm.

**Fig. S4:**
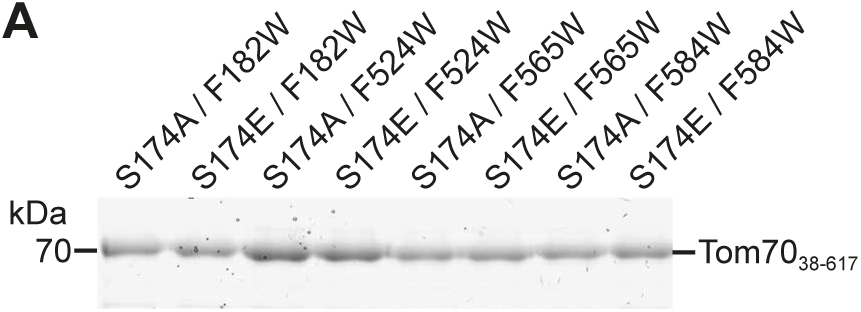
**(A)** Coomassie staining of Tom70 variants purified from *E. coli*.

## ACKNOWLEDGMENTS

We thank Prof. Ralf Erdmann and Prof. Lars Leichert for generously sharing reagents and equipment and Prof. Nikolaus Pfanner for generously sharing antibodies. We thank Prof. Lena Pernas for manuscript feedback and helpful discussion.

## REFERENCES

Alvarez-Guerra, I., E. Block, F. Broeskamp, S. Gabrijelcic, T. Infant, A. de Ory, L. Habernig, C. Andreasson, T.P. Levine, J.L. Hoog, and S. Buttner. 2024. LDO proteins and Vac8 form a vacuole-lipid droplet contact site to enable starvation-induced lipophagy in yeast. Dev Cell. 59:759–775 e755.

Araiso, Y., A. Tsutsumi, J. Qiu, K. Imai, T. Shiota, J. Song, C. Lindau, L.S. Wenz, H. Sakaue, K. Yunoki, S. Kawano, J. Suzuki, M. Wischnewski, C. Schutze, H. Ariyama, T. Ando, T. Becker, T. Lithgow, N. Wiedemann, N. Pfanner, M. Kikkawa, and T. Endo. 2019. Structure of the mitochondrial import gate reveals distinct preprotein paths. Nature. 575:395–401.

Bernhard, W., F. Haguenau, A. Gautier, and C. Oberling. 1952. [Submicroscopical structure of cytoplasmic basophils in the liver, pancreas and salivary gland; study of ultrafine slices by electron microscope]. Z Zellforsch Mikrosk Anat. 37:281–300.

Bernhard, W., and C. Rouiller. 1956. Close topographical relationship between mitochondria and ergastoplasm of liver cells in a definite phase of cellular activity. J Biophys Biochem Cytol. 2:73–78.

Brandherm, L., A.M. Kobas, M. Klohn, Y. Bruggemann, S. Pfaender, J. Rassow, and S. Kreimendahl. 2021. Phosphorylation of SARS-CoV-2 Orf9b Regulates Its Targeting to Two Binding Sites in TOM70 and Recruitment of Hsp90. Int J Mol Sci. 22.

Brix, J., K. Dietmeier, and N. Pfanner. 1997. Differential recognition of preproteins by the purified cytosolic domains of the mitochondrial import receptors Tom20, Tom22, and Tom70. J Biol Chem. 272:20730–20735.

Dekker, P.J., M.T. Ryan, J. Brix, H. Muller, A. Honlinger, and N. Pfanner. 1998. Preprotein translocase of the outer mitochondrial membrane: molecular dissection and assembly of the general import pore complex. Mol Cell Biol. 18:6515–6524.

Diep, D.T.V., J. Collado, M. Hugenroth, R.M. Fausten, L. Percifull, M. Walte, C. Schuberth, O. Schmidt, R. Fernandez-Busnadiego, and M. Bohnert. 2024. A metabolically controlled contact site between vacuoles and lipid droplets in yeast. Dev Cell. 59:740–758 e710.

Eisenberg-Bord, M., N. Shai, M. Schuldiner, and M. Bohnert. 2016. A Tether Is a Tether Is a Tether: Tethering at Membrane Contact Sites. Dev Cell. 39:395–409.

Eisenberg-Bord, M., N. Zung, J. Collado, L. Drwesh, E.J. Fenech, A. Fadel, N. Dezorella, Y.S. Bykov, D. Rapaport, R. Fernandez-Busnadiego, and M. Schuldiner. 2021. Cnm1 mediates nucleus-mitochondria contact site formation in response to phospholipid levels. J Cell Biol. 220.

El Atab, O., B. Gupta, Z. Han, R. Darwiche, S. Cottier, J. Stribny, and R. Schneiter. 2025. A yeast-based in vivo assay complements in vitro and in silico approaches to characterize sterol-binding by Saccharomyces cerevisiae Lam/Ltc proteins. J Biol Chem. 301:110663.

Elbaz-Alon, Y., M. Eisenberg-Bord, V. Shinder, S.B. Stiller, E. Shimoni, N. Wiedemann, T. Geiger, and M. Schuldiner. 2015. Lam6 Regulates the Extent of Contacts between Organelles. Cell Rep. 12:7–14.

Fenech, E.J., M. Kupervaser, A. Boshnakovska, S. Ravid, I.G. Castro, Y. Asraf, S. Callegari, C. Lenz, H. Urlaub, P. Rehling, and M. Schuldiner. 2025. Profiling the LAM Family of Contact Site Tethers Provides Insights into Their Regulation and Function. Contact (Thousand Oaks). 8:25152564251321770.

Gatta, A.T., L.H. Wong, Y.Y. Sere, D.M. Calderon-Norena, S. Cockcroft, A.K. Menon, and T.P. Levine. 2015. A new family of StART domain proteins at membrane contact sites has a role in ER-PM sterol transport. Elife. 4.

Ghisaidoobe, A.B., and S.J. Chung. 2014. Intrinsic tryptophan fluorescence in the detection and analysis of proteins: a focus on Forster resonance energy transfer techniques. Int J Mol Sci. 15:22518–22538.

Hönscher, C., M. Mari, K. Auffarth, M. Bohnert, J. Griffith, W. Geerts, M. van der Laan, M. Cabrera, F. Reggiori, and C. Ungermann. 2014. Cellular metabolism regulates contact sites between vacuoles and mitochondria. Dev Cell. 30:86–94.

Janke, C., M.M. Magiera, N. Rathfelder, C. Taxis, S. Reber, H. Maekawa, A. Moreno-Borchart, G. Doenges, E. Schwob, E. Schiebel, and M. Knop. 2004. A versatile toolbox for PCR-based tagging of yeast genes: new fluorescent proteins, more markers and promoter substitution cassettes. Yeast. 21:947–962.

John Peter, A.T., C. Petrungaro, M. Peter, and B. Kornmann. 2022. METALIC reveals interorganelle lipid flux in live cells by enzymatic mass tagging. Nat Cell Biol. 24:996–1004.

Kakimoto, Y., S. Tashiro, R. Kojima, Y. Morozumi, T. Endo, and Y. Tamura. 2018. Visualizing multiple inter-organelle contact sites using the organelle-targeted split-GFP system. Sci Rep. 8:6175.

Koch, C., S. Lenhard, M. Raschle, C. Prescianotto-Baschong, A. Spang, and J.M. Herrmann. 2024. The ER-SURF pathway uses ER-mitochondria contact sites for protein targeting to mitochondria. EMBO Rep. 25:2071–2096.

Kornmann, B., E. Currie, S.R. Collins, M. Schuldiner, J. Nunnari, J.S. Weissman, and P. Walter. 2009. An ER-mitochondria tethering complex revealed by a synthetic biology screen. Science. 325:477–481.

Kors, S., S.M. Kurian, J.L. Costello, and M. Schrader. 2022. Controlling contacts-Molecular mechanisms to regulate organelle membrane tethering. Bioessays. 44:e2200151.

Kreimendahl, S., and J. Rassow. 2020. The Mitochondrial Outer Membrane Protein Tom70-Mediator in Protein Traffic, Membrane Contact Sites and Innate Immunity. Int J Mol Sci. 21.

Kreimendahl, S., J. Schwichtenberg, K. Gunnewig, L. Brandherm, and J. Rassow. 2020. The selectivity filter of the mitochondrial protein import machinery. BMC Biol. 18:156.

Lahiri, S., J.T. Chao, S. Tavassoli, A.K. Wong, V. Choudhary, B.P. Young, C.J. Loewen, and W.A. Prinz. 2014. A conserved endoplasmic reticulum membrane protein complex (EMC) facilitates phospholipid transfer from the ER to mitochondria. PLoS Biol. 12:e1001969.

Lee, S., and K.T. Min. 2018. The Interface Between ER and Mitochondria: Molecular Compositions and Functions. Mol Cells. 41:1000–1007.

Li, C., A. Wen, B. Shen, J. Lu, Y. Huang, and Y. Chang. 2011. FastCloning: a highly simplified, purification-free, sequence- and ligation-independent PCR cloning method. BMC Biotechnol. 11:92.

Li, J., W. Cui, and B. Sha. 2010. The structural plasticity of Tom71 for mitochondrial precursor translocations. Acta Crystallogr Sect F Struct Biol Cryst Commun. 66:985–989.

Li, J., X. Qian, J. Hu, and B. Sha. 2009. Molecular chaperone Hsp70/Hsp90 prepares the mitochondrial outer membrane translocon receptor Tom71 for preprotein loading. J Biol Chem. 284:23852–23859.

Mills, R.D., J. Trewhella, T.W. Qiu, T. Welte, T.M. Ryan, T. Hanley, R.B. Knott, T. Lithgow, and T.D. Mulhern. 2009. Domain organization of the monomeric form of the Tom70 mitochondrial import receptor. J Mol Biol. 388:1043–1058.

Murley, A., R.D. Sarsam, A. Toulmay, J. Yamada, W.A. Prinz, and J. Nunnari. 2015. Ltc1 is an ER-localized sterol transporter and a component of ER-mitochondria and ER-vacuole contacts. J Cell Biol. 209:539–548.

Murley, A., J. Yamada, B.J. Niles, A. Toulmay, W.A. Prinz, T. Powers, and J. Nunnari. 2017. Sterol transporters at membrane contact sites regulate TORC1 and TORC2 signaling. J Cell Biol. 216:2679–2689.

Ng, M.Y.W., C. Charsou, A. Lapao, S. Singh, L. Trachsel-Moncho, S.W. Schultz, S. Nakken, M.J. Munson, and A. Simonsen. 2022. The cholesterol transport protein GRAMD1C regulates autophagy initiation and mitochondrial bioenergetics. Nat Commun. 13:6283.

Schmidt, O., A.B. Harbauer, S. Rao, B. Eyrich, R.P. Zahedi, D. Stojanovski, B. Schonfisch, B. Guiard, A. Sickmann, N. Pfanner, and C. Meisinger. 2011. Regulation of mitochondrial protein import by cytosolic kinases. Cell. 144:227–239.

Scorrano, L., M.A. De Matteis, S. Emr, F. Giordano, G. Hajnoczky, B. Kornmann, L.L. Lackner, T.P. Levine, L. Pellegrini, K. Reinisch, R. Rizzuto, T. Simmen, H. Stenmark, C. Ungermann, and M. Schuldiner. 2019. Coming together to define membrane contact sites. Nat Commun. 10:1287.

Solsona-Vilarrasa, E., R. Fucho, S. Torres, S. Nunez, N. Nuno-Lambarri, C. Enrich, C. Garcia-Ruiz, and J.C. Fernandez-Checa. 2019. Cholesterol enrichment in liver mitochondria impairs oxidative phosphorylation and disrupts the assembly of respiratory supercomplexes. Redox Biol. 24:101214.

Su, J., D. Liu, F. Yang, M.Q. Zuo, C. Li, M.Q. Dong, S. Sun, and S.F. Sui. 2022. Structural basis of Tom20 and Tom22 cytosolic domains as the human TOM complex receptors. Proc Natl Acad Sci U S A. 119:e2200158119.

Tong, J., M.K. Manik, and Y.J. Im. 2018. Structural basis of sterol recognition and nonvesicular transport by lipid transfer proteins anchored at membrane contact sites. Proc Natl Acad Sci U S A. 115:E856–E865.

Tucker, K., and E. Park. 2019. Cryo-EM structure of the mitochondrial protein-import channel TOM complex at near-atomic resolution. Nat Struct Mol Biol. 26:1158–1166.

Vance, J.E. 1990. Phospholipid synthesis in a membrane fraction associated with mitochondria. J Biol Chem. 265:7248–7256.

Walter, C., A. Marada, T. Suhm, R. Ernsberger, V. Muders, C. Kucukkose, P. Sanchez-Martin, Z. Hu, A. Aich, S. Loroch, F.A. Solari, D. Poveda-Huertes, A. Schwierzok, H. Pommerening, S. Matic, J. Brix, A. Sickmann, C. Kraft, J. Dengjel, S. Dennerlein, T. Brummer, F.N. Vogtle, and C. Meisinger. 2021. Global kinome profiling reveals DYRK1A as critical activator of the human mitochondrial import machinery. Nat Commun. 12:4284.

Wiedemann, N., N. Pfanner, and M.T. Ryan. 2001. The three modules of ADP/ATP carrier cooperate in receptor recruitment and translocation into mitochondria. EMBO J. 20:951–960.

Wu, Y., and B. Sha. 2006. Crystal structure of yeast mitochondrial outer membrane translocon member Tom70p. Nat Struct Mol Biol. 13:589–593.

Xiberras, J., M. Klein, and E. Nevoigt. 2019. Glycerol as a substrate for Saccharomyces cerevisiae based bioprocesses - Knowledge gaps regarding the central carbon catabolism of this ‘non-fermentable’ carbon source. Biotechnol Adv. 37:107378.

Young, J.C., N.J. Hoogenraad, and F.U. Hartl. 2003. Molecular chaperones Hsp90 and Hsp70 deliver preproteins to the mitochondrial import receptor Tom70. Cell. 112:41–50.

Zung, N., and M. Schuldiner. 2020. New horizons in mitochondrial contact site research. Biol Chem. 401:793–809.

